# Critical Reassessment of Dinoflagellate Species Diversity in the Black Sea

**DOI:** 10.64898/2026.12.18.775230

**Authors:** Aleksandr F. Krakhmalnyi, Igor V. Goncharenko, Maxim A. Krakhmalnyi, Yuri B. Okolodkov, Galyna V. Terenko

**Affiliations:** Laboratory of Preservation and Biodiversity Renewal, Institute for Evolutionary Ecology of National Academy of Sciences of Ukraine. 37 Acad. Lebedev Str., Kyiv 03143, Ukraine; Department of Ecological Monitoring, Institute for Evolutionary Ecology of National Academy of Sciences of Ukraine. 37 Acad. Lebedev Str., Kyiv 03143, Ukraine; Department of Medical Biology and Sports Dietetics, National University of Ukraine on Physical Education and Sport. 1 Fizkultury Str., Kyiv 03150, Ukraine; Department of Phytoecology, Institute for Evolutionary Ecology of National Academy of Sciences of Ukraine. 37 Acad. Lebedev Str., Kyiv 03143, Ukraine; Laboratorio de Botánica Marina y Planctología, Instituto de Ciencias Marinas y Pesquerías, Universidad Veracruzana. Mar Mediterraneo 314, Fracc. Costa Verde, Boca del Río 94294, Veracruz, Mexico; IFREMER, COAST. Place de la Croix, F-29900 Concarneau, France

**Keywords:** dinoflagellates, Black Sea, biodiversity data, taxonomic verification

## Abstract

This study presents the results of original investigations of dinoflagellate diversity in the Black Sea conducted between 1986 and 2026, combined with a comprehensive analysis of published records covering the period from 1886 to 2026. We propose a novel evidence-based approach to the critical reassessment of dinoflagellate diversity by evaluating the reliability of available species records. A critically evaluated checklist of Black Sea dinoflagellates comprising 443 species and infraspecific taxa was compiled. The reliability of the occurrence of each taxon was assessed using a specifically developed set of criteria, with particular attention to the availability of documentary evidence supporting species records, including line drawings and light and electron micrographs. Documentary confirmation sufficient for reliable taxonomic identification was found for only 131 species and infraspecific taxa. The results revealed that a substantial proportion of historical records lack adequate diagnostic documentation, limiting the reliability of current estimates of dinoflagellate diversity in the region. The occurrence of 110 dinoflagellate species was confirmed by original investigations and documented by line drawings and light and scanning electron micrographs. Nine dinoflagellate species are reported from the Black Sea for the first time. The findings highlight the need to verify the dinoflagellate species composition for an accurate assessment of the biodiversity and ecological state of the Black Sea, both in fundamental research and in operational and long-term marine environmental monitoring.

## Introduction

> *“…in order to do good work on geographic distribution, ecology and biology we have to do good taxonomy…”* (Balech, 1980)

The Black Sea (BS) is a unique semi-enclosed water body located between Europe and Asia, with an area of ca. 423,000 km². It has a total volume of 547,000 km^3^ and a maximum depth of ca. 2200 m. It connects to the Sea of Marmara through the narrow Bosporus Strait and to the Sea of Azov via the Kerch Strait. Due to its geographical isolation and hydrological features, the BS is characterized by pronounced stratification of water masses and a unique chemical composition. The hydrological regime of the BS is largely determined by the inflow of freshwater from major rivers – Danube, Dnipro and Dniester, as well as by water exchange with the Sea of Marmara. Mean surface salinity ranges from 10–18 in coastal areas and river estuaries to 22–22.5 in offshore deepwater areas, which is significantly lower than the oceanic average (∼35). The deep waters are characterized by almost constant salinity and abnormally high concentrations of dissolved hydrogen sulfide (H_2_S) below the depths of 150–200 m, caused by anaerobic decomposition of organic matter and poor deepwater oxygenation (Murray *et al*. 1991; Özsoy & Ünlüata 1997; Sorokin 1982, 2002).

Hydrochemical parameters, including dissolved oxygen concentration, mineralization, and nutrient levels, show pronounced vertical and seasonal variability. The upper water layers are well oxygenated and highly productive due to photosynthetic organisms, whereas the deeper layers remain anoxic (Sorokin 2002; Oğuz *et al*. 2005).

At present, the BS ecosystem is undergoing substantial transformations, primarily driven by anthropogenic impact. Alterations in river hydrology, together with increased inputs of nutrients and pollutants, are leading to deterioration in seawater quality and significant changes in the structure and functioning of marine biota (Mee 1992; Zaitsev & Alexandrov 1998; Kideys 2002).

Dinoflagellates play a key role in primary production, functioning of marine trophic networks, and also take part in the self-purification processes of the water column. It is known that approximately 80 species of dinoflagellates are toxic and frequently cause mass mortality of marine fauna (Hallegraeff 2002; Moestrup & Calado 2018). At least 23 of them have been recorded in the BS (Krakhmalnyi *et al*. 2018, 2024a; Goncharenko *et al*. 2021; Terenko & Krakhmalnyi 2022). In this context, the creation of a taxonomically accurate and critically verified checklist of the BS dinoflagellates is of particular importance for ecosystem assessment, environmental monitoring, and evidence-based conservation decision-making.

In recent decades, interest in the dinoflagellates of the BS has grown considerably. The increasing availability of high-quality light and electron microscopy, as well as the introduction of molecular-genetic methods, have made it possible not only to detect taxa new to the region, but also to assess the validity of some species previously reported for the BS. It has been established that some identifications from earlier lists turned out to be erroneous or insufficiently substantiated (Velikova & Larsen 1999; Krakhmalnyi *et al*. 2004, 2024b), whereas new records, redescriptions, and descriptions of the species new to science have demonstrated a high species richness of this group in the BS (Krakhmalnyi 2001, 2005; Krakhmalnyi & Terenko 2002a,b; Vershinin & Morton 2005; Vershinin & Velikova 2008; Krakhmalnyi *et al*. 2023a,b; Tillmann *et al*. 2025; Terenko *et al*. 2026; Tillmann & Dzhembekova 2026).

These findings highlight the need for, compiling an up-to-date verified checklist, in which each taxon is identified with high accuracy and documented with illustrations, descriptions, light and electron micrographs, and, when possible, molecular-genetic data, becomes critically important. Only such an approach allows the species list to be considered scientifically sound. Otherwise, misidentifications, outdated nomenclature, and unsubstantiated records distort our understanding of biodiversity, prevent accurate analyses of community spatio-temporal dynamics, and hinder effective marine environment management.

The first comprehensive checklist of the BS dinoflagellates, including species and infraspecific taxa (hereinafter including the type taxa), was published by Morozova-Vodyanitskaya (1948) and included 100 species and infraspecific taxa, covering the period of research from 1886 to 1948. Subsequently, the list was expanded: in the 1960s (Ivanov 1965; 171 taxa) and in the early 1990s (Krakhmalnyi 1994; 201 taxa). In the late 1990s and early 2000s, regional checklists were published for specific coastal areas: Ukrainian (Zaitsev & Alexandrov 1998), Georgian (Gvarishvili 1998; Komakhidze & Mazmanidi 1998), Turkish (Ozturk 1999; Turkoglu & Koray 2002; Eker-Develi & Velikova 2009), Bulgarian (Moncheva & Krastev 1997; Konsulov 1998; Velikova 1998; Moncheva *et al*. 2001; Moncheva & Parr 2010), and Romanian (Petranu 1997). Checklists for the whole BS were also published by Gómez & Boicenco (2004), Krakhmalnyi *et al*. (2006), Nesterova *et al*. (2006), Terenko (2007), and Krakhmalnyi *et al*. (2018), bringing the total number of species and infraspecific taxa to 447. A detailed history of studies, systematic composition, and changes in the species composition throughout the history of dinoflagellates research in the BS are presented in Krakhmalnyi *et al*. (2012, 2018).

Thus, to date, a vast amount of data has been accumulated on the species composition of dinoflagellates in the BS. However, a checklist of the BS dinoflagellates cannot yet be considered fully reliable. Most species and infraspecific taxa were merely listed in published species inventories without critical evaluation, with varying degrees of identification accuracy, without the application of standardized criteria, and without the preservation of specimens for subsequent verification. In scientific publications, species identifications were rarely supported by illustrations or other types of evidence.

The present study aimed to perform a comprehensive assessment of the dinoflagellate species composition in the BS, thus creating a reliable basis for ecological, toxicological, and monitoring studies of the BS biota.

## Materials and Methods

The study is based on original research data obtained in the northwestern BS between 1986 and 2026, combined with a critical analysis of publications on the BS dinoflagellates spanning 1886–2026. Original investigations involved the examination of samples using light microscopy (LM) and scanning electron microscopy (SEM). Given the long period covered by these investigations (1986–2026), various microscope models and imaging techniques were used.

The geographic coverage of the literature-based analysis encompasses all areas of the BS – from its northwestern shelf and Crimea to the Caucasus, Georgia, Turkey, Bulgaria, and Romania. The current state of knowledge regarding individual taxa, as well as data from the Global Biodiversity Information Facility (GBIF) for the BS and other regions of the world’s oceans, were also analyzed. Particular attention was paid to the reliability of species identification and the documentary evidence supporting the occurrence of each taxon.

The list of dinoflagellate species is provided in accordance with AlgaeBase (Guiry & Guiry 2026), except for one taxon absent in the database – *Kryptoperidinium triquetrum* var. *ponticum* (Roukhiyajnen) Krachmalny, 2011: 301–304. In addition, the dinoflagellate species name *Prorocentrum compressum* (Bailey) Abé ex Dodge is retained here, as it is erroneously treated in AlgaeBase as a synonym of the diatom *Tryblionella compressa* (Bailey) Poulin 1990: 96, fig. 98.

Corrections were also made to citations: *Protoperidinium knipowitschii* (Usachev) Balech 1974: 68, 73. (synonym: *Protoperidinium paulseni* (Pavillard) Balech 1974: 64) (Krakhmalnyi *et al*. 2024b); *Glochidinium penardiforme* (Lemmermann) Boltovskoy, 2000 – *Glochidinium penardiforme* (Lindemann) Boltovskoy; *Prorocentrum caspicum* (Kiselev) Krachmalny; *Prorocentrum lima* (Ehrenberg) Stein *– P. lima* (Ehrenberg) Dodge; *Protoperidinium oblongum* (Aurivillius) Parke & Dodge *– P. oblongum* (Schiller) Abé; *Oxytoxum mitra* (Stein) Schröder –*O. mitra* Stein.

In the course of the verification, articles and monographs on the morphology, taxonomy, and distribution of dinoflagellates from both the BS and other regions of the world’s oceans were used.

When assessing the reliability of the presence of a given dinoflagellate species in the BS, we considered publications that merely mention the species, documented records in the BS (descriptions, drawings, micrographs taken using light microscopy (LM) and scanning electron microscopy (SEM), as well as GBIF data for both the world’s oceans and the BS). In five cases, species identification was confirmed by molecular-genetic data – *Amphidoma pontica* Tillmann & Dzhembekova, *Azadinium luciferelloides* Tillmann & Akselman, *A. trinitatum* Tillmann & Nézan, *Scrippsiella phycobiana* Tillmann & Dzhembekova, and *Blixaea quinquecornis* (Abé) Gottschling (Terenko *et al*. 2026).

After compiling a general list of dinoflagellate species, based on the literature on the BS and original data, we assessed the frequency of mentions of individual species and the reliability of their inclusion in the overall checklist of dinoflagellates in the BS. The reliability assessment does not imply either species abundance or other population characteristics; it concerns only the probability of including/excluding a given species in the overall BS dinoflagellate list, i.e., the degree of certainty regarding its presence in the BS.

The following indicators were used as inputs:

1. The number of records of a particular species in the literature on the BS.

2. Documentary evidence of the species’ presence in the BS (line drawings, descriptions, LM and SEM micrographs).

3. Extent of scientific knowledge of the species, including other regions of the world’s oceans (literature data on morphology and geographical distribution).

4. Consistency of the species’ occurrence in the BS throughout the entire history of research.

5. The total number of records of the taxon in the world’s oceans (GBIF data).

6. The number of records of the taxon in the BS (GBIF data).

None of the indicators alone is sufficient. Therefore, an average (integrated) indicator was calculated, taking into account all listed parameters, to increase the reliability of the overall probability assessment of a species’ presence in the BS. Thus, the reliability of the overall estimate of species occurrence in the BS is improved.

Indicators (P1–P6) were converted to a 4-point scale to equalize the weights of each component in the average calculation. Since the indicators differ in data type – from quantitative continuous (number of mentions in literature and GBIF records) to qualitative (presence or absence of microscopy images, drawings, descriptions, etc.) – the conversion to a 4-point scale depended on the type of primary data. For quantitative indicators, logarithmic transformation was applied; for qualitative ones, a score was assigned based on the significance of the mention.

In the logarithmic transformation, the base of the logarithm was selected so that the maximum value of the indicator after transformation equaled 4. This method was chosen because indicators, such as the number of literature mentions and GBIF records, are highly unevenly distributed, with a predominance of low values. In the absence of GBIF occurrence records, a species was assigned a score of 0 according to the adopted scale. In some cases, the highest probability value (4) was assigned to species lacking a GBIF profile because these taxa were either originally described from the BS, e.g., *Kryptoperidinium terenkoviae* Terenko, Krachmalny, Chomérat & Yurga (Terenko *et al*. 2026), or their occurrence in the BS was confirmed by line drawings and micrographs, including those produced by the authors of the present study.

The indicators were converted to point scores as follows:

P1: 1 – from 1 to 3 mentions in publications on the BS; 2 – from 4 to 11 mentions; 3 – from 12 to 34; 4 – from 35 to 61;

P2: 1 – mention in lists only; 2 – drawings and descriptions; 3 – LM micrographs; 4 – SEM micrographs and occasionally molecular data;

P3: 1 – original drawing and taxon description (holotype); 2 – other researchers’ drawings and descriptions; 3 – LM micrographs; 4 – SEM micrographs;

P4: 1 – recorded only in one period; 2 – in two periods; 3 – in three periods; 4 – in all study periods;

P5: 0 – no data in GBIF; 1 – from 1 to 76 records; 2 – from 79 to 1443; 3 – from 1451 to 22401; 4 – from 28530 to 114157;

P6: 0 – no data in GBIF for the BS; 1 – from 1 to 9 records; 2 – from 10 to 51; 3 – from 60 to 220; 4 – from 239 to 603.

Subsequently, the arithmetic mean P (probability of occurrence) was calculated as P = (P1 + P2 + … + P6)/6, which is the resulting estimate of the reliability of including a species in the overall list of the BS dinoflagellates. The value of P ranged from 0.00 to 4.00 (maximum). Based on P, taxa were assigned to one of the four categories: species whose presence in the BS is unlikely (0.00–1.00), species with a low probability of occurrence in the BS (1.01–2.00), species with a moderate probability of occurrence in the BS (2.01–3.00), and species with a high probability of occurrence in the BS (3.01–4.00) (Table 1).

**Table 1.** Critically evaluated checklist of Black Sea dinoflagellates.

| 1 | 2 | 3 | 4 | 5 | 6 | 7 | 8 | 9 | 10 | 11 |
| Taxonomic name | N1 | P1 | P2 | P3 | P4 | N2 | P5 | N3 | P6 | **P** |
|---|---|---|---|---|---|---|---|---|---|---|
| *Akashiwo sanguinea* (Hirasaka) Hansen & Moestrup\* (Fig. 1, A) | 39 | 4 | 4 | 4 | 3 | 8689 | 3 | 21 | 2 | **4,00** |
| *Alexandrium minutum* Halim\* (Fig. 1, B) | 6 | 2 | 4 | 4 | 1 | 21474 | 3 | 0 | 0 | **4,00** |
| *Alexandrium monilatum* (Howell) Balech | 5 | 2 | 1 | 4 | 2 | 147 | 2 | 0 | 0 | **1,83** |
| *Alexandrium ostenfeldii* (Paulsen) Balech & Tangen | 13 | 3 | 1 | 4 | 3 | 1182 | 2 | 2 | 1 | **2,33** |
| *Alexandrium pseudogonyaulax* (Biecheler) Horiguchi ex Kita & Fukuyo | 2 | 1 | 1 | 4 | 1 | 4610 | 3 | 0 | 0 | **1,67** |
| *Alexandrium tamarense* (Lebour) Balech\* (Fig. 1, C) | 5 | 2 | 4 | 4 | 1 | 2691 | 3 | 0 | 0 | **4,00** |
| *Amphidinium acutissimum* Schiller | 8 | 2 | 1 | 2 | 1 | 1443 | 2 | 1 | 1 | **1,50** |
| *Amphidinium adriaticum* Molinari & Guiry | 2 | 1 | 1 | 1 | 2 | -1 | 0 | -1 | 0 | **0,83** |
| *Amphidinium conradii* (Conrad) Schiller | 4 | 2 | 1 | 1 | 1 | 0 | 0 | 0 | 0 | **0,83** |
| *Amphidinium cucurbita* Kofoid & Swezy | 4 | 2 | 1 | 1 | 2 | -1 | 0 | -1 | 0 | **0,00** |
| *Amphidinium curvatum* Schiller | 5 | 2 | 1 | 1 | 2 | -1 | 0 | -1 | 0 | **0,00** |
| *Amphidinium flagellans* Schiller | 4 | 2 | 1 | 1 | 2 | 533 | 2 | 0 | 0 | **1,33** |
| *Amphidinium fusiforme* Martin | 3 | 1 | 1 | 1 | 1 | 214 | 2 | 0 | 0 | **1,00** |
| *Amphidinium globosum* Schröder | 5 | 2 | 1 | 2 | 2 | 56 | 1 | 0 | 0 | **1,33** |
| *Amphidinium inflatum* Kofoid | 3 | 1 | 1 | 1 | 1 | 2 | 1 | 0 | 0 | **0,83** |
| *Amphidinium klebsii* f. *ponticum* Roukhiyajnen\* (Fig. 1, D) | 1 | 1 | 2 | 1 | 1 | -1 | 0 | -1 | 0 | **4,00** |
| *Amphidinium klebsii* Kofoid & Swezy | 3 | 1 | 1 | 1 | 1 | 13 | 1 | 0 | 0 | **0,83** |
| *Amphidinium lanceolatum* Schröder | 6 | 2 | 1 | 1 | 2 | 546 | 2 | 1 | 1 | **1,50** |
| *Amphidinium manannini* Herdman | 2 | 1 | 1 | 1 | 1 | -1 | 0 | -1 | 0 | **0,00** |
| *Amphidinium operculatum* Claparède & Lachmann | 14 | 3 | 1 | 4 | 3 | 776 | 2 | 0 | 0 | **2,17** |
| *Amphidinium sphenoides* Wulff | 4 | 2 | 1 | 3 | 1 | 2892 | 3 | 0 | 0 | **1,67** |
| *Amphidinium steinii* Lemmermann | 2 | 1 | 1 | 4 | 1 | 472 | 2 | 0 | 0 | **1,50** |
| *Amphidinium stigmatum* Schiller | 2 | 1 | 1 | 1 | 1 | -1 | 0 | -1 | 0 | **0,00** |
| *Amphidinium turbo* Kofoid & Swezy | 2 | 1 | 1 | 2 | 1 | 117 | 2 | 0 | 0 | **1,17** |
| *Amphidoma languida* Tillmann, Salas & Elbrächter\* | 1 | 1 | 4 | 4 | 1 | -1 | 0 | -1 | 0 | **4,00** |
| *Amphidoma nucula* Stein | 1 | 1 | 1 | 4 | 1 | 2 | 1 | 0 | 0 | **1,33** |
| *Amphidoma pontica* Tillmann & Dzhembekova\* (Fig. 1, E) | 1 | 1 | 4 | 1 | 1 | -1 | 0 | -1 | 0 | **4,00** |
| *Amphisolenia bidentata* Schröder | 2 | 1 | 3 | 4 | 1 | 1268 | 2 | 0 | 0 | **1,83** |
| *Amylax triacantha* (Jørgensen) Sournia | 9 | 2 | 1 | 4 | 4 | 1784 | 3 | 0 | 0 | **2,33** |
| *Apocalathium aciculiferum* (Lemmermann) Craveiro et al.\* (Fig. 1, F) | 11 | 2 | 2 | 4 | 3 | 149 | 2 | 0 | 0 | **4,00** |
| *Archaeperidinium minutum* (Kofoid) Jørgensen\* (Fig. 1, G) | 11 | 2 | 4 | 4 | 3 | 1764 | 3 | 1 | 1 | **4,00** |
| *Azadinium luciferelloides* Tillmann & Akselman\* | 1 | 1 | 4 | 4 | 1 | -1 | 0 | -1 | 0 | **4,00** |
| *Azadinium obesum* Tillmann & Elbrächter\*<sup>+</sup> (Fig. 1, H) | 0 | 0 | 0 | 4 | 1 | -1 | 0 | -1 | 0 | **4,00** |
| *Azadinium spinosum* Elbrächter & Tillmann\* (Fig. 1, I) | 1 | 1 | 4 | 4 | 1 | 257 | 2 | 1 | 1 | **4,00** |
| *Azadinium trinitatum* Tillmann & Nézan\* | 1 | 1 | 4 | 4 | 1 | 1 | 1 | 0 | 0 | **4,00** |
| *Balechina gracilis* (Bergh) Gómez, Artigas & Gast | 3 | 1 | 1 | 3 | 1 | 1 | 1 | 0 | 0 | **1,17** |
| *Blixaea quinquecornis* (Abé) Gottschling\* (Fig. 1, J) | 3 | 1 | 4 | 4 | 1 | 1494 | 3 | 0 | 0 | **4,00** |
| *Borghiella pascheri* (Suchlandt) Moestrup | 3 | 1 | 1 | 3 | 1 | 0 | 0 | 0 | 0 | **1,00** |
| *Bysmatrum subsalsum* (Ostenfeld) Faust & Steidinger | 2 | 1 | 1 | 4 | 1 | 118 | 2 | 0 | 0 | **1,50** |
| *Centrodinium intermedium* Pavillard | 1 | 1 | 1 | 3 | 1 | 7 | 1 | 0 | 0 | **1,17** |
| *Ceratium brachyceros* Daday<sup>+</sup> (Fig. 1, K) | 0 | 0 | 0 | 3 | 1 | -1 | 0 | -1 | 0 | **4,00** |
| *Ceratium cornutum* (Ehrenberg) Claparède & Lachmann | 2 | 1 | 1 | 4 | 1 | 390 | 2 | 0 | 0 | **1,50** |
| *Ceratium hirundinella* (Müller) Dujardin\* (Fig. 1, L) | 7 | 2 | 3 | 4 | 4 | 2658 | 3 | 0 | 0 | **4,00** |
| *Ceratium hirundinella* f. *austriacum* (Zederbauer) Bachmann | 1 | 1 | 1 | 2 | 1 | 7 | 1 | 0 | 0 | **1,00** |
| *Ceratium hirundinella* f. *brachyceroides* Schröder | 1 | 1 | 1 | 2 | 1 | 0 | 0 | 0 | 0 | **0,83** |
| *Ceratium hirundinella* f. *carinthiacum* (Zederbauer) Bachmann | 1 | 1 | 1 | 2 | 1 | -1 | 0 | -1 | 0 | **0,00** |
| *Ceratium hirundinella* f. *furcoides* (Levander) Schröder | 1 | 1 | 1 | 2 | 1 | 0 | 0 | 0 | 0 | **0,83** |
| *Ceratium hirundinella* f. *piburgense* (Zederbauer) Bachmann | 1 | 1 | 1 | 2 | 1 | 0 | 0 | 0 | 0 | **0,83** |
| *Ceratium hirundinella* f. *robustum* (Amberg) Bachmann | 1 | 1 | 1 | 2 | 1 | -1 | 0 | -1 | 0 | **0,00** |
| *Ceratium hirundinella* f. s*ilesiacum* Schröder | 1 | 1 | 1 | 2 | 1 | 6 | 1 | 0 | 0 | **1,00** |
| *Chimonodinium lomnickii* (Wołoszyńska) Craveiro et al.\* (Fig. 1, M) | 1 | 1 | 2 | 4 | 1 | 26 | 1 | 0 | 0 | **4,00** |
| *Cladopyxis brachiolata* Stein | 4 | 2 | 1 | 4 | 2 | 430 | 2 | 1 | 1 | **2,00** |
| *Cochlodinium adriaticum* Schiller | 12 | 3 | 1 | 2 | 4 | -1 | 0 | -1 | 0 | **0,00** |
| *Cochlodinium archimedes* (Pouchet) Lemmermann | 8 | 2 | 1 | 2 | 3 | 15 | 1 | 1 | 1 | **1,67** |
| *Cochlodinium brandtii* Wulff | 7 | 2 | 1 | 3 | 2 | 30 | 1 | 0 | 0 | **1,50** |
| *Cochlodinium lebourae* Kofoid & Swezy | 4 | 2 | 1 | 2 | 2 | 2 | 1 | 0 | 0 | **1,33** |
| *Cochlodinium pupa* Lebour (Fig. 1, N) | 3 | 1 | 1 | 2 | 2 | 101 | 2 | 0 | 0 | **4,00** |
| *Corythodinium brunellii* (Rampi) Gómez | 1 | 1 | 1 | 2 | 1 | -1 | 0 | -1 | 0 | **0,00** |
| *Corythodinium compressum* (Kofoid) Taylor | 1 | 1 | 1 | 2 | 1 | -1 | 0 | -1 | 0 | **0,00** |
| *Corythodinium diploconus* (Stein) Taylor | 1 | 1 | 1 | 2 | 1 | 479 | 2 | 0 | 0 | **1,17** |
| *Cystodinium bataviense* Klebs | 5 | 2 | 1 | 3 | 2 | 10 | 1 | 0 | 0 | **1,50** |
| *Cystodinium cornifax* (Schilling) Klebs | 1 | 1 | 1 | 3 | 1 | 13 | 1 | 0 | 0 | **1,17** |
| *Dinophysis acuminata* Claparède & Lachmann\* (Fig. 1, O) | 39 | 4 | 4 | 4 | 4 | 60729 | 4 | 6 | 1 | **4,00** |
| *Dinophysis acuta* Ehrenberg\* (Fig. 1, P) | 37 | 4 | 4 | 4 | 4 | 12201 | 3 | 13 | 2 | **4,00** |
| *Dinophysis amandula* Sournia | 3 | 1 | 1 | 4 | 1 | 111 | 2 | 0 | 0 | **1,50** |
| *Dinophysis apiculata* Meunier | 6 | 2 | 1 | 4 | 2 | 0 | 0 | 0 | 0 | **1,50** |
| *Dinophysis arctica* Mereschkowsky | 8 | 2 | 1 | 4 | 3 | 154 | 2 | 0 | 0 | **2,00** |
| *Dinophysis caudata* f. *acutiformis* Kofoid & Skogsberg | 2 | 1 | 1 | 2 | 2 | 19 | 1 | 7 | 1 | **1,33** |
| *Dinophysis caudata* Saville-Kent\* (Fig. 1, Q) | 49 | 4 | 4 | 3 | 4 | 12631 | 3 | 7 | 1 | **4,00** |
| *Dinophysis cuneiformis* Schiller | 1 | 1 | 1 | 1 | 1 | 0 | 0 | 0 | 0 | **0,67** |
| *Dinophysis dentata* Schiller | 5 | 2 | 1 | 2 | 1 | -1 | 0 | -1 | 0 | **0,00** |
| *Dinophysis fortii* Pavillard\* (Fig. 1, R) | 41 | 4 | 4 | 4 | 4 | 5487 | 3 | 27 | 2 | **4,00** |
| *Dinophysis hastata* Stein\* (Fig. 1, S) | 26 | 3 | 4 | 4 | 4 | 3547 | 3 | 2 | 1 | **4,00** |
| *Dinophysis infundibulus* Schiller | 1 | 1 | 1 | 4 | 1 | 35 | 1 | 0 | 0 | **1,33** |
| *Dinophysis irregularis* (Lebour) Balech | 2 | 1 | 1 | 1 | 1 | 166 | 2 | 0 | 0 | **1,00** |
| *Dinophysis islandica* Paulsen | 4 | 2 | 1 | 1 | 1 | 14 | 1 | 0 | 0 | **1,00** |
| *Dinophysis laevis* Claparède & Lachmann | 1 | 1 | 1 | 1 | 1 | 4 | 1 | 0 | 0 | **0,83** |
| *Dinophysis norvegica* Claparède & Lachmann | 13 | 3 | 1 | 4 | 2 | 12420 | 3 | 0 | 0 | **2,17** |
| *Dinophysis odiosa* (Pavillard) Tai & Skogsberg (Fig. 2, A) | 3 | 1 | 1 | 4 | 1 | 2428 | 3 | 0 | 0 | **4,00** |
| *Dinophysis ovum* Schütt\* (Fig. 2, B) | 6 | 2 | 2 | 3 | 4 | 3175 | 3 | 10 | 2 | **4,00** |
| *Dinophysis parva* Schiller | 2 | 1 | 1 | 4 | 1 | -1 | 0 | -1 | 0 | **0,00** |
| *Dinophysis parvula* (Schütt) Balech (Fig. 2, C) | 4 | 2 | 1 | 4 | 1 | 1578 | 3 | 0 | 0 | **4,00** |
| *Dinophysis punctata* Jørgensen | 3 | 1 | 1 | 4 | 1 | 42 | 1 | 0 | 0 | **1,33** |
| *Dinophysis recurva* Kofoid & Skogsberg | 2 | 1 | 1 | 2 | 1 | 458 | 2 | 0 | 0 | **1,17** |
| *Dinophysis sacculus* Stein\* (Fig. 2, D) | 40 | 4 | 3 | 4 | 4 | 7960 | 3 | 13 | 2 | **4,00** |
| *Dinophysis schuttii* Murray & Whitting | 3 | 1 | 1 | 4 | 2 | 1675 | 3 | 0 | 0 | **1,83** |
| *Dinophysis similis* Kofoid & Skogsberg | 3 | 1 | 1 | 4 | 1 | 21 | 1 | 0 | 0 | **1,33** |
| *Dinophysis sphaerica* Stein | 13 | 3 | 1 | 4 | 3 | 538 | 2 | 1 | 1 | **2,33** |
| *Dinophysis sphaeroidea* (Schiller) Balech | 12 | 3 | 1 | 1 | 4 | 1 | 1 | 5 | 1 | **1,83** |
| *Dinophysis tripos* Gourret | 10 | 2 | 1 | 4 | 4 | 7520 | 3 | 3 | 1 | **2,50** |
| *Dinosphaera palustris* (Lemmermann) Kofoid & Michener | 1 | 1 | 1 | 2 | 1 | 0 | 0 | 0 | 0 | **0,83** |
| *Diplopelta asymmetrica* (Mangin) Lebour ex Balech | 3 | 1 | 1 | 4 | 1 | -1 | 0 | -1 | 0 | **0,00** |
| *Diplopsalis lenticula* Bergh\* (Fig. 2, E) | 51 | 4 | 4 | 4 | 4 | 2391 | 3 | 61 | 3 | **4,00** |
| *Diplopsalis lenticula* f. *globularis* Kisselev | 3 | 1 | 1 | 1 | 1 | -1 | 0 | -1 | 0 | **0,00** |
| *Diplopsalopsis bomba* (Stein ex Jörgensen) Dodge & Toriumi | 2 | 1 | 1 | 4 | 1 | 1632 | 3 | 0 | 0 | **1,67** |
| *Diplopsalopsis orbicularis* (Paulsen) Meunier\* (Fig. 2, F) | 14 | 3 | 4 | 2 | 4 | 123 | 2 | 1 | 1 | **4,00** |
| *Durinskia agilis* (Kofoid & Swezy) Saburova, Chomérat & Hoppenrath | 16 | 3 | 1 | 4 | 4 | 51 | 1 | 10 | 2 | **2,50** |
| *Durinskia dybowskii* (Wołoszyńska) Carty (Fig. 2, G) | 1 | 1 | 1 | 4 | 1 | 40 | 1 | 0 | 0 | **4,00** |
| *Durinskia oculata* (Stein) Hansen & Flaim | 3 | 1 | 1 | 4 | 2 | 2 | 1 | 1 | 1 | **1,67** |
| *Ensiculifera carinata* Matsuoka et al.\* (Fig. 2, H) | 2 | 1 | 4 | 4 | 2 | 1224 | 2 | 0 | 0 | **4,00** |
| *Ensiculifera tyrrhenica* (Balech) Zhun Li et al.\* (Fig. 2, I) | 2 | 1 | 4 | 4 | 1 | -1 | 0 | -1 | 0 | **4,00** |
| *Glenodiniopsis uliginosa* (Schilling) Wołoszyńska | 3 | 1 | 1 | 4 | 3 | 5 | 1 | 0 | 0 | **1,67** |
| *Glenodinium behningii* (Lindemann) Kisselev | 7 | 2 | 1 | 1 | 3 | -1 | 0 | -1 | 0 | **0,00** |
| *Glenodinium inflatum* Meunier | 8 | 2 | 1 | 1 | 3 | -1 | 0 | -1 | 0 | **0,00** |
| *Glenodinium obliquum* Pouchet | 7 | 2 | 1 | 1 | 3 | 11 | 1 | 2 | 1 | **1,50** |
| *Glenodinium paululum* Lindemann | 28 | 3 | 1 | 1 | 4 | 92 | 2 | 81 | 3 | **2,33** |
| *Glenodinium pilula* (Ostenfeld) Schiller | 23 | 3 | 2 | 1 | 4 | 48 | 1 | 43 | 2 | **2,17** |
| *Glenodinium pulvisculus* (Ehrenberg) Stein | 7 | 2 | 1 | 3 | 4 | 16 | 1 | 10 | 2 | **2,17** |
| *Glochidinium penardiforme* (Lindemann) Boltovskoy | 5 | 2 | 1 | 4 | 2 | 12 | 1 | 4 | 1 | **1,83** |
| *Gonyaulax africana* Schiller | 2 | 1 | 1 | 1 | 1 | -1 | 0 | -1 | 0 | **0,00** |
| *Gonyaulax birostris* Stein | 2 | 1 | 1 | 4 | 1 | 294 | 2 | 0 | 0 | **1,50** |
| *Gonyaulax clevei* Ostenfeld | 8 | 2 | 1 | 1 | 2 | 0 | 0 | 0 | 0 | **1,00** |
| *Gonyaulax cochleae* Meunier | 15 | 3 | 1 | 1 | 2 | 112 | 2 | 3 | 1 | **1,67** |
| *Gonyaulax diegensis* Kofoid | 22 | 3 | 1 | 4 | 4 | 493 | 2 | 5 | 1 | **2,50** |
| *Gonyaulax digitale* (Pouchet) Kofoid (Fig. 2, J) | 30 | 3 | 1 | 4 | 4 | 4093 | 3 | 3 | 1 | **4,00** |
| *Gonyaulax elegans* Rampi | 2 | 1 | 1 | 1 | 1 | -1 | 0 | -1 | 0 | **0,00** |
| *Gonyaulax fragilis* (Schütt) Kofoid | 4 | 2 | 1 | 4 | 2 | 931 | 2 | 1 | 1 | **2,00** |
| *Gonyaulax gracilis* Schiller | 3 | 1 | 1 | 4 | 1 | -1 | 0 | -1 | 0 | **0,00** |
| *Gonyaulax lebouriae* Balech | 9 | 2 | 1 | 1 | 3 | -1 | 0 | -1 | 0 | **0,00** |
| *Gonyaulax minima* Matzenauer | 23 | 3 | 1 | 1 | 4 | 59 | 1 | 24 | 2 | **2,00** |
| *Gonyaulax minuta* Kofoid & Michener | 2 | 1 | 1 | 1 | 1 | 24 | 1 | 0 | 0 | **0,83** |
| *Gonyaulax monacantha* Pavillard | 4 | 2 | 1 | 1 | 1 | 1710 | 3 | 0 | 0 | **1,33** |
| *Gonyaulax monospina* Rampi | 2 | 1 | 1 | 4 | 1 | -1 | 0 | -1 | 0 | **0,00** |
| *Gonyaulax polygramma* Stein\* | 42 | 4 | 4 | 4 | 4 | 19332 | 3 | 3 | 1 | **4,00** |
| *Gonyaulax scrippsae* Kofoid (Fig. 2, K) | 21 | 3 | 1 | 4 | 4 | 1369 | 2 | 4 | 1 | **4,00** |
| *Gonyaulax spinifera* (Claparède & Lachmann) Diesing\* | 38 | 4 | 4 | 4 | 4 | 10267 | 3 | 88 | 3 | **4,00** |
| *Gonyaulax turbynei* Murray & Whitting | 1 | 1 | 1 | 3 | 1 | 800 | 2 | 0 | 0 | **1,33** |
| *Gymnodinium agiliforme* Schiller | 18 | 3 | 1 | 1 | 4 | 6 | 1 | 5 | 1 | **1,83** |
| *Gymnodinium albulum* Lindemann | 1 | 1 | 1 | 1 | 1 | -1 | 0 | -1 | 0 | **0,00** |
| *Gymnodinium antarcticum* Thessen, Patterson & Murray | 2 | 1 | 1 | 2 | 1 | 3 | 1 | 0 | 0 | **1,00** |
| *Gymnodinium arcticum* Wulff | 4 | 2 | 1 | 1 | 1 | 536 | 2 | 6 | 1 | **1,33** |
| *Gymnodinium arcuatum* Kofoid | 3 | 1 | 1 | 1 | 1 | 1 | 1 | 0 | 0 | **0,83** |
| *Gymnodinium auratum* Kofoid & Swezy | 2 | 1 | 1 | 1 | 2 | 8 | 1 | 0 | 0 | **1,00** |
| *Gymnodinium aureolum* (Hulburt) Hansen | 3 | 1 | 1 | 4 | 1 | 1760 | 3 | 0 | 0 | **1,67** |
| *Gymnodinium biconicum* Schiller | 4 | 2 | 1 | 1 | 1 | 322 | 2 | 0 | 0 | **1,17** |
| *Gymnodinium cnecoides* Harris | 1 | 1 | 1 | 1 | 1 | 76 | 1 | 0 | 0 | **0,83** |
| *Gymnodinium dissimile* Kofoid & Swezy | 2 | 1 | 1 | 2 | 1 | 0 | 0 | 0 | 0 | **0,83** |
| *Gymnodinium eurytopum* Skuja | 1 | 1 | 1 | 1 | 1 | 0 | 0 | 0 | 0 | **0,67** |
| *Gymnodinium excavatum* Van Meel | 3 | 1 | 1 | 1 | 1 | 1 | 1 | 0 | 0 | **0,83** |
| *Gymnodinium flavum* Kofoid & Swezy | 4 | 2 | 1 | 1 | 2 | 43 | 1 | 1 | 1 | **1,33** |
| *Gymnodinium fuscum* (Ehrenberg) Stein | 10 | 2 | 1 | 4 | 2 | 128 | 2 | 39 | 2 | **2,17** |
| *Gymnodinium galeaeforme* Matzenauer | 2 | 1 | 1 | 2 | 1 | 23 | 1 | 0 | 0 | **1,00** |
| *Gymnodinium gibbera* Schiller | 2 | 1 | 1 | 1 | 2 | 21 | 1 | 0 | 0 | **1,00** |
| *Gymnodinium grammaticum* (Pouchet) Kofoid & Swezy | 7 | 2 | 1 | 1 | 2 | 38 | 1 | 0 | 0 | **1,17** |
| *Gymnodinium hamulus* Kofoid & Swezy | 2 | 1 | 1 | 1 | 2 | 5 | 1 | 0 | 0 | **1,00** |
| *Gymnodinium impudicum* (Fraga & Bravo) Hansen & Moestrup\* | 2 | 1 | 1 | 4 | 1 | 1184 | 2 | 0 | 0 | **4,00** |
| *Gymnodinium inversum* Nygaard | 3 | 1 | 1 | 1 | 1 | 1 | 1 | 0 | 0 | **0,83** |
| *Gymnodinium kowalevskii* Pitzik | 4 | 2 | 1 | 1 | 2 | 0 | 0 | 239 | 4 | **1,67** |
| *Gymnodinium lachmannii* Kent | 2 | 1 | 1 | 1 | 2 | 19 | 1 | 0 | 0 | **1,00** |
| *Gymnodinium lacustre* Schiller | 5 | 2 | 1 | 1 | 1 | 99 | 2 | 0 | 0 | **1,17** |
| *Gymnodinium lanskoi* Rouchiyajnen\* | 2 | 1 | 1 | 1 | 1 | 0 | 0 | 0 | 0 | **4,00** |
| *Gymnodinium lantzschii* Utermöhl | 3 | 1 | 1 | 1 | 1 | 101 | 2 | 0 | 0 | **1,00** |
| *Gymnodinium latum* Skuja | 1 | 1 | 1 | 1 | 1 | 2 | 1 | 0 | 0 | **0,83** |
| *Gymnodinium marinum* Kent | 6 | 2 | 1 | 1 | 2 | 79 | 2 | 0 | 0 | **1,33** |
| *Gymnodinium minor* Lebour | 6 | 2 | 1 | 1 | 3 | 685 | 2 | 0 | 0 | **1,50** |
| *Gymnodinium mirabile* Pénard | 15 | 3 | 1 | 4 | 2 | 9 | 1 | 0 | 0 | **1,83** |
| *Gymnodinium najadeum* Schiller | 26 | 3 | 1 | 1 | 4 | 230 | 2 | 112 | 3 | **2,33** |
| *Gymnodinium neapolitanum* Schiller (Fig. 2, L) | 15 | 3 | 1 | 1 | 4 | 17 | 1 | 17 | 2 | **4,00** |
| *Gymnodinium palustre* Schilling | 1 | 1 | 1 | 3 | 1 | -1 | 0 | -1 | 0 | **0,00** |
| *Gymnodinium paradoxum* Schilling | 10 | 2 | 1 | 2 | 2 | 4 | 1 | 1 | 1 | **1,50** |
| *Gymnodinium paulseinii* Schiller | 1 | 1 | 1 | 1 | 1 | 8 | 1 | 0 | 0 | **0,83** |
| *Gymnodinium punctatum* Pouchet | 3 | 1 | 1 | 1 | 1 | 18 | 1 | 0 | 0 | **0,83** |
| *Gymnodinium pygmaeum* Lebour | 6 | 2 | 1 | 1 | 1 | 28 | 1 | 0 | 0 | **1,00** |
| *Gymnodinium radiatum* Kofoid & Swezy\* | 4 | 2 | 4 | 1 | 1 | 0 | 0 | 0 | 0 | **4,00** |
| *Gymnodinium rhomboides* Schütt\* | 22 | 3 | 2 | 1 | 4 | 685 | 2 | 4 | 1 | **4,00** |
| *Gymnodinium semidivisum* Schilling | 4 | 2 | 1 | 1 | 2 | 0 | 0 | 0 | 0 | **1,00** |
| *Gymnodinium simplex* (Lachmann) Kofoid & Swezy (Fig. 2, M) | 20 | 3 | 1 | 3 | 3 | 1319 | 2 | 42 | 2 | **4,00** |
| *Gymnodinium sphaericum* (Calkins) Kofoid & Swezy | 2 | 1 | 1 | 1 | 1 | 3 | 1 | 2 | 1 | **1,00** |
| *Gymnodinium stellatum* Hulburt | 5 | 2 | 1 | 1 | 1 | 16 | 1 | 0 | 0 | **1,00** |
| *Gymnodinium sulcatum* Kofoid & Swezy | 9 | 2 | 1 | 1 | 3 | 5 | 1 | 3 | 1 | **1,50** |
| *Gymnodinium uberrimum* (Allman) Kofoid & Swezy | 14 | 3 | 1 | 2 | 2 | 900 | 2 | 11 | 2 | **2,00** |
| *Gymnodinium variabile* Herdman | 8 | 2 | 1 | 2 | 2 | 866 | 2 | 0 | 0 | **1,50** |
| *Gymnodinium wulffii* Schiller | 19 | 3 | 1 | 3 | 2 | 241 | 2 | 72 | 3 | **2,33** |
| *Gyrodinium britannia* Kofoid & Swezy | 6 | 2 | 1 | 3 | 2 | 59 | 1 | 0 | 0 | **1,50** |
| *Gyrodinium capsulatum* Kofoid & Swezy | 4 | 2 | 1 | 2 | 2 | 1 | 1 | 0 | 0 | **1,33** |
| *Gyrodinium contortum* (Schütt) Kofoid & Swezy | 1 | 1 | 1 | 1 | 1 | -1 | 0 | -1 | 0 | **0,00** |
| *Gyrodinium cornutum* (Pouchet) Kofoid & Swezy | 7 | 2 | 1 | 1 | 1 | -1 | 0 | -1 | 0 | **0,00** |
| *Gyrodinium dorsum* Kofoid & Swezy | 5 | 2 | 1 | 1 | 2 | -1 | 0 | -1 | 0 | **0,00** |
| *Gyrodinium flavum* Kofoid | 1 | 1 | 1 | 1 | 1 | 3 | 1 | 0 | 0 | **0,83** |
| *Gyrodinium foliaceum* Kofoid & Swezy | 1 | 1 | 1 | 1 | 1 | -1 | 0 | -1 | 0 | **0,00** |
| *Gyrodinium fusiforme* Kofoid & Swezy (Fig. 2, N) | 15 | 3 | 1 | 4 | 3 | 6494 | 3 | 50 | 2 | **4,00** |
| *Gyrodinium fusus* (Meunier) Akselman\* (Fig. 2, O) | 4 | 2 | 3 | 4 | 2 | 1270 | 2 | 0 | 0 | **4,00** |
| *Gyrodinium helveticum* (Penard) Takano & Horiguchi | 15 | 3 | 1 | 4 | 4 | 574 | 2 | 0 | 0 | **2,33** |
| *Gyrodinium heterostriatum* (Kofoid & Swezy) Gómez, Artigas & Gast | 5 | 2 | 1 | 2 | 1 | -1 | 0 | -1 | 0 | **0,00** |
| *Gyrodinium hyalinum* (Schilling) Kofoid & Swezy | 2 | 1 | 1 | 1 | 2 | 4 | 1 | 0 | 0 | **1,00** |
| *Gyrodinium lachryma* (Meunier) Kofoid & Swezy (Fig. 2, P) | 24 | 3 | 1 | 3 | 3 | 1358 | 2 | 8 | 1 | **4,00** |
| *Gyrodinium nasutum* (Wulff) Schiller | 13 | 3 | 1 | 1 | 3 | 15 | 1 | 0 | 0 | **1,50** |
| *Gyrodinium ovum* (Schütt) Kofoid & Swezy | 3 | 1 | 1 | 1 | 1 | -1 | 0 | -1 | 0 | **0,00** |
| *Gyrodinium pellucidum* (Wulff) Schiller | 4 | 2 | 1 | 1 | 1 | 5 | 1 | 1 | 1 | **1,17** |
| *Gyrodinium pingue* (Schütt) Kofoid & Swezy | 22 | 3 | 1 | 4 | 3 | 220 | 2 | 60 | 3 | **2,67** |
| *Gyrodinium prunus* (Wulff) Lebour | 3 | 1 | 1 | 3 | 2 | 290 | 2 | 0 | 0 | **1,50** |
| *Gyrodinium pusillum* (Schilling) Kofoid & Swezy | 6 | 2 | 1 | 1 | 1 | 2 | 1 | 0 | 0 | **1,00** |
| *Gyrodinium spirale* (Bergh) Kofoid & Swezy (Fig. 2, Q) | 19 | 3 | 1 | 4 | 4 | 16417 | 3 | 1 | 1 | **4,00** |
| *Gyrodinium wulffii* Schiller | 2 | 1 | 1 | 1 | 1 | 2 | 1 | 1 | 1 | **1,00** |
| *Herdmania litoralis* Dodge (Fig. 2, R) | 4 | 2 | 1 | 4 | 2 | 874 | 2 | 0 | 0 | **4,00** |
| *Heterocapsa pygmaea* Lobelich III, Schmidt & Sherley<sup>+</sup> (Fig. 2, S) | 0 | 0 | 0 | 3 | 1 | -1 | 0 | -1 | 0 | **4,00** |
| *Heterocapsa rotundata* (Lohmann) Hansen (Fig. 2, T) | 12 | 3 | 1 | 4 | 2 | 22401 | 3 | 0 | 0 | **4,00** |
| *Heterodinium mediterraneum* Pavillard | 2 | 1 | 1 | 2 | 2 | 510 | 2 | 0 | 0 | **1,33** |
| *Heterodinium murrayi* Kofoid | 2 | 1 | 1 | 1 | 1 | -1 | 0 | -1 | 0 | **0,00** |
| *Heterodinium sphaeroideum* Kofoid\* | 1 | 1 | 4 | 3 | 1 | -1 | 0 | -1 | 0 | **4,00** |
| *Huia caspica* (Ostenfeld) Gu et al. (Fig. 3, A) | 10 | 2 | 1 | 3 | 2 | -1 | 0 | -1 | 0 | **4,00** |
| *Hypnodinium sphaericum* Klebs | 8 | 2 | 1 | 3 | 4 | 0 | 0 | 2 | 1 | **1,83** |
| *Jadwigia neglecta* (Schilling) Moestrup | 3 | 1 | 1 | 3 | 1 | 0 | 0 | 0 | 0 | **1,00** |
| *Kapelodinium vestifici* (Schütt) Boutrup, Moestrup & Daugbjerg | 9 | 2 | 1 | 3 | 3 | 30 | 1 | 0 | 0 | **1,67** |
| *Karenia brevis* (Davis) Hansen & Moestrup | 3 | 1 | 1 | 4 | 1 | 405 | 2 | 0 | 0 | **1,50** |
| *Kofoidinium velleloides* Pavillard | 1 | 1 | 1 | 3 | 1 | 3258 | 3 | 0 | 0 | **1,50** |
| *Kolkwitziella acuta* (Apstein) Elbrächter (Fig. 3, B) | 4 | 2 | 1 | 3 | 3 | 18 | 1 | 0 | 0 | **4,00** |
| *Kryptoperidinium terenkoviae* Terenko, Krachmalny, Chomérat & Yurga\* (Fig. 3, C) | 1 | 1 | 4 | 1 | 1 | -1 | 0 | -1 | 0 | **4,00** |
| *Kryptoperidinium triquetrum* (Ehrenberg) Tillmann et al.\* | 41 | 4 | 4 | 3 | 4 | 871 | 2 | 3 | 1 | **4,00** |
| *Kryptoperidinium triquetrum* var. *ponticum* (Roukhiyajnen) Krachmalny\* | 2 | 1 | 2 | 1 | 2 | -1 | 0 | -1 | 0 | **4,00** |
| *Lebouridinium glaucum* (Lebour) Gómez et al. (Fig. 3, D) | 6 | 2 | 1 | 1 | 1 | 224 | 2 | 0 | 0 | **4,00** |
| *Lessardia elongata* Saldarriaga & Taylor\* (Fig. 3, E) | 22 | 3 | 4 | 4 | 3 | 2230 | 3 | 3 | 1 | **4,00** |
| *Levanderina fissa* (Levander) Moestrup et al. (Fig. 3, F) | 14 | 3 | 1 | 4 | 4 | 254 | 2 | 6 | 1 | **4,00** |
| *Lingulaulax polyedra* (Stein) Head, Mertens & Fensome\* (Fig. 3, G) | 49 | 4 | 4 | 4 | 4 | 786 | 2 | 12 | 2 | **4,00** |
| *Margalefidinium citron* (Kofoid & Swezy) Gómez, Richlen & Anderson | 15 | 3 | 1 | 2 | 4 | 4 | 1 | 3 | 1 | **2,00** |
| *Margalefidinium polykrikoides* (Margalef) Gómez, Richlen & Anderson (Fig. 3, H) | 10 | 2 | 1 | 4 | 1 | 1229 | 2 | 0 | 0 | **4,00** |
| *Mesoporos perforatus* (Gran) Lillick\* | 18 | 3 | 4 | 4 | 4 | 3814 | 3 | 10 | 2 | **4,00** |
| *Micracanthodinium bacilliferum* (Schiller) Deflandre | 3 | 1 | 1 | 2 | 1 | 180 | 2 | 0 | 0 | **1,17** |
| *Micracanthodinium setiferum* (Lohmann) Deflandre | 3 | 1 | 1 | 4 | 2 | 514 | 2 | 0 | 0 | **1,67** |
| *Monaster rete* Schütt | 8 | 2 | 1 | 4 | 1 | 340 | 2 | 0 | 0 | **1,67** |
| *Naiadinium polonicum* (Wołoszyńska) Carty<sup>+</sup> (Fig. 3, I) | 0 | 0 | 0 | 4 | 1 | 20 | 1 | 0 | 0 | **4,00** |
| *Noctiluca scintillans* (Macartney) Kofoid & Swezy\* (Fig. 3, J) | 24 | 3 | 1 | 4 | 4 | 40112 | 4 | 51 | 2 | **4,00** |
| *Nusuttodinium aeruginosum* (Stein) Takano & Horiguchi | 4 | 2 | 1 | 4 | 1 | 83 | 2 | 0 | 0 | **1,67** |
| *Nusuttodinium amphidinioides* (Geitler) Takano & Horiguchi | 5 | 2 | 1 | 3 | 2 | 147 | 2 | 0 | 0 | **1,67** |
| *Oblea rotunda* (Lebour) Balech & Sournia\* (Fig. 3, K) | 21 | 3 | 4 | 4 | 4 | 1240 | 2 | 3 | 1 | **4,00** |
| *Opisthoaulax vorticella* (Stein) Calado | 10 | 2 | 1 | 3 | 4 | 7 | 1 | 2 | 1 | **2,00** |
| *Oxyphysis oxytoxoides* Kofoid | 5 | 2 | 1 | 1 | 1 | 2714 | 3 | 0 | 0 | **1,33** |
| *Oxyrrhis marina* Dujardin | 1 | 1 | 1 | 1 | 1 | 996 | 2 | 8 | 1 | **1,17** |
| *Oxytoxum adriaticum* Schiller | 3 | 1 | 1 | 2 | 1 | 26 | 1 | 0 | 0 | **1,00** |
| *Oxytoxum caudatum* Schiller | 3 | 1 | 1 | 3 | 1 | 1553 | 3 | 0 | 0 | **1,50** |
| *Oxytoxum gladiolus* Stein | 4 | 2 | 1 | 2 | 1 | 733 | 2 | 0 | 0 | **1,33** |
| *Oxytoxum laticeps* Schiller | 1 | 1 | 1 | 1 | 1 | 3096 | 3 | 0 | 0 | **1,17** |
| *Oxytoxum lohmannii* Tillmann & Gottschling\* (Fig. 3, L) | 14 | 3 | 4 | 4 | 3 | 2572 | 3 | 0 | 0 | **4,00** |
| *Oxytoxum milneri* Murray & Whitting | 2 | 1 | 1 | 4 | 1 | 1786 | 3 | 0 | 0 | **1,67** |
| *Oxytoxum mitra* Stein | 2 | 1 | 1 | 2 | 1 | 83 | 2 | 0 | 0 | **1,17** |
| *Oxytoxum parvum* Schiller | 3 | 1 | 1 | 1 | 2 | 1082 | 2 | 0 | 0 | **1,17** |
| *Oxytoxum reticulatum* (Stein) Schütt | 2 | 1 | 1 | 4 | 1 | 312 | 2 | 0 | 0 | **1,50** |
| *Oxytoxum scolopax* Stein | 2 | 1 | 1 | 4 | 1 | 13409 | 3 | 0 | 0 | **1,67** |
| *Oxytoxum sphaeroideum* Stein | 2 | 1 | 1 | 1 | 1 | 525 | 2 | 0 | 0 | **1,00** |
| *Oxytoxum turbo* Kofoid | 3 | 1 | 1 | 3 | 1 | 106 | 2 | 0 | 0 | **1,33** |
| *Oxytoxum variabile* Schiller | 11 | 2 | 1 | 4 | 3 | 1861 | 3 | 0 | 0 | **2,17** |
| *Oxytoxum viride* Schiller | 3 | 1 | 1 | 3 | 2 | -1 | 0 | -1 | 0 | **0,00** |
| *Palaeophalacroma unicinctum* Schiller | 1 | 1 | 1 | 4 | 1 | 548 | 2 | 0 | 0 | **1,50** |
| *Palatinus apiculatus* (Ehrenberg) Craveiro et al. | 2 | 1 | 1 | 4 | 1 | 42 | 1 | 1 | 1 | **1,50** |
| *Parvodinium cunningtonii* (Lemmermann) Pandeirada et al.\* (Fig. 3, M) | 2 | 1 | 1 | 4 | 1 | -1 | 0 | -1 | 0 | **4,00** |
| *Parvodinium elpatiewskyi* (Ostenfeld) Kretschmann et al.\* (Fig. 3, N) | 2 | 1 | 1 | 4 | 1 | 9 | 1 | 0 | 0 | **4,00** |
| *Parvodinium inconspicuum* (Lemmermann) Carty | 11 | 2 | 1 | 4 | 3 | 250 | 2 | 0 | 0 | **2,00** |
| *Parvodinium lubieniense* (Wołoszyńska) Carty | 1 | 1 | 1 | 4 | 1 | 2 | 1 | 0 | 0 | **1,33** |
| *Parvodinium pusillum* (Pénard) Carty | 11 | 2 | 1 | 3 | 3 | 153 | 2 | 0 | 0 | **1,83** |
| *Parvodinium umbonatum* (Stein) Carty | 11 | 2 | 1 | 4 | 3 | 266 | 2 | 0 | 0 | **2,00** |
| *Paulsenella chaetoceratis* (Paulsen) Chatton | 7 | 2 | 1 | 2 | 3 | 3 | 1 | 0 | 0 | **1,50** |
| *Pentapharsodinium dalei* Indelicato & Loeblich III\* | 2 | 1 | 4 | 4 | 1 | 240 | 2 | 0 | 0 | **4,00** |
| *Peridiniella catenata* (Levander) Balech | 3 | 1 | 1 | 4 | 1 | 3223 | 3 | 0 | 0 | **1,67** |
| *Peridiniella danica* (Paulsen) Okolodkov & Dodge\* | 24 | 3 | 4 | 4 | 4 | 2017 | 3 | 1 | 1 | **4,00** |
| *Peridiniella sphaeroidea* Kofoid & Michener\* (Fig. 3, O) | 1 | 1 | 4 | 4 | 4 | -1 | 0 | -1 | 0 | **4,00** |
| *Peridiniopsis quadridens* (Stein) Bourrelly | 4 | 2 | 1 | 4 | 1 | 10 | 1 | 1 | 1 | **1,67** |
| *Peridinium bipes* Stein (Fig. 3, P) | 9 | 2 | 1 | 4 | 3 | 400 | 2 | 6 | 1 | **4,00** |
| *Peridinium cinctum* (Müller) Ehrenberg\* (Fig. 3, Q) | 19 | 3 | 4 | 4 | 3 | 188 | 2 | 5 | 1 | **4,00** |
| *Peridinium raciborskii* Wołoszyńska | 1 | 1 | 1 | 3 | 1 | 0 | 0 | 0 | 0 | **1,00** |
| *Peridinium volzii* Lemmermann<sup>+</sup> (Fig. 3, R) | 0 | 0 | 0 | 4 | 1 | 124 | 2 | 0 | 0 | **4,00** |
| *Peridinium willei* Huitfeld-Kaas (Fig. 3, S) | 6 | 2 | 1 | 4 | 4 | 326 | 2 | 4 | 1 | **4,00** |
| *Petalodinium porcelio* Cachon & M. Cachon | 2 | 1 | 1 | 2 | 1 | 1 | 1 | 0 | 0 | **1,00** |
| *Phalacroma acutum* (Schütt) Pavillard (Fig. 3, T) | 4 | 2 | 1 | 2 | 2 | -1 | 0 | -1 | 0 | **4,00** |
| *Phalacroma cuneus* Schütt | 1 | 1 | 1 | 4 | 1 | 390 | 2 | 0 | 0 | **1,50** |
| *Phalacroma favus* Kofoid & Michener | 8 | 2 | 1 | 4 | 1 | 716 | 2 | 0 | 0 | **1,67** |
| *Phalacroma minutum* Cleve | 6 | 2 | 1 | 3 | 2 | 4 | 1 | 0 | 0 | **1,50** |
| *Phalacroma mucronatum* Kofoid & Skogsberg | 1 | 1 | 1 | 2 | 1 | 1 | 1 | 0 | 0 | **1,00** |
| *Phalacroma ovatum* (Claparède & Lachmann) Jørgensen | 11 | 2 | 1 | 2 | 3 | 3 | 1 | 1 | 1 | **1,67** |
| *Phalacroma oxytoxoides* (Kofoid) Gómez, Lopez-Garcia & Moreira | 1 | 1 | 1 | 2 | 1 | 1375 | 2 | 0 | 0 | **1,17** |
| *Phalacroma pulchellum* Lebour | 13 | 3 | 1 | 4 | 4 | 130 | 2 | 3 | 1 | **2,50** |
| *Phalacroma rotundatum* (Claparède & Lachmann) Kofoid & Michener\* (Fig. 4, A) | 49 | 4 | 3 | 4 | 4 | 9265 | 3 | 60 | 3 | **4,00** |
| *Phalacroma rudgei* Murray & Whitting (Fig. 4, B) | 7 | 2 | 1 | 3 | 4 | 26 | 1 | 0 | 0 | **4,00** |
| *Plectodinium nucleovolvatum* Biecheler | 2 | 1 | 1 | 3 | 2 | -1 | 0 | -1 | 0 | **0,00** |
| *Podolampas elegans* Schütt | 3 | 1 | 1 | 4 | 1 | 2078 | 3 | 0 | 0 | **1,67** |
| *Podolampas palmipes* Stein | 1 | 1 | 1 | 4 | 1 | 4572 | 3 | 0 | 0 | **1,67** |
| *Podolampas spinifera* Okamura | 4 | 2 | 1 | 3 | 2 | 1889 | 3 | 0 | 0 | **1,83** |
| *Polykrikos geminatus* (Schütt) Qiu & Lin | 8 | 2 | 1 | 3 | 2 | 12 | 1 | 0 | 0 | **1,50** |
| *Polykrikos hartmannii* Zimmermann | 5 | 2 | 1 | 4 | 1 | 58 | 1 | 0 | 0 | **1,50** |
| *Polykrikos kofoidi* Chatton (Fig. 4, C) | 16 | 3 | 1 | 3 | 4 | 961 | 2 | 2 | 1 | **4,00** |
| *Polykrikos schwartzii* Bütschli | 20 | 3 | 1 | 4 | 2 | 6739 | 3 | 4 | 1 | **2,33** |
| *Preperidinium meunieri* (Pavillard) Elbrächter (Fig. 4, D) | 26 | 3 | 1 | 4 | 3 | 430 | 2 | 0 | 0 | **4,00** |
| *Pronoctiluca acuta* (Lohmann) Schiller | 10 | 2 | 1 | 3 | 2 | 1155 | 2 | 0 | 0 | **1,67** |
| *Pronoctiluca pelagica* Fabre-Domergue | 16 | 3 | 1 | 3 | 2 | 2712 | 3 | 5 | 1 | **2,17** |
| *Pronoctiluca spinifera* (Lohmann) Schiller | 4 | 2 | 1 | 4 | 2 | 2305 | 3 | 0 | 0 | **2,00** |
| *Prorocentrum aporum* (Schiller) Dodge | 8 | 2 | 1 | 2 | 2 | 274 | 2 | 0 | 0 | **1,50** |
| *Prorocentrum asymmetrica* (Wislouch) Krachmalny | 2 | 1 | 1 | 1 | 2 | -1 | 0 | -1 | 0 | **0,00** |
| *Prorocentrum balticum* (Lachmann) Loeblich III | 27 | 3 | 1 | 4 | 4 | 2915 | 3 | 8 | 1 | **2,67** |
| *Prorocentrum caspicum* (Kiselev) Krachmalny, nom. illeg. | 6 | 2 | 1 | 1 | 2 | -1 | 0 | -1 | 0 | **0,00** |
| *Prorocentrum cordatum* (Ostenfeld) Dodge\* (Fig. 4, F) | 54 | 4 | 4 | 4 | 4 | 21643 | 3 | 603 | 4 | **4,00** |
| *Prorocentrum cordatum* var. *aralensis* (Kiselev) Krachmalny | 6 | 2 | 1 | 1 | 2 | -1 | 0 | -1 | 0 | **0,00** |
| *Prorocentrum compressum* (Bailey) Abé ex Dodge\* (Fig. 4, E) | 58 | 4 | 4 | 4 | 4 | 3744 | 3 | 7 | 1 | **4,00** |
| *Prorocentrum dentatum* Stein\* (Fig. 4, G) | 6 | 2 | 4 | 4 | 1 | 1451 | 3 | 0 | 0 | **4,00** |
| *Prorocentrum gracile* Schütt | 3 | 1 | 1 | 4 | 1 | 6571 | 3 | 0 | 0 | **1,67** |
| *Prorocentrum lima* (Ehrenberg) Dodge\* (Fig. 4, H) | 27 | 3 | 4 | 4 | 4 | 2862 | 3 | 115 | 3 | **4,00** |
| *Prorocentrum maximum* (Gourret) Schiller | 7 | 2 | 1 | 2 | 1 | 208 | 2 | 10 | 2 | **1,67** |
| *Prorocentrum micans* Ehrenberg\* (Fig. 4, I) | 56 | 4 | 4 | 4 | 4 | 34089 | 4 | 171 | 3 | **4,00** |
| *Prorocentrum micans* f. *duplex* Krachmalny & Terenko\* (Fig. 4, J) | 4 | 2 | 4 | 4 | 1 | -1 | 0 | -1 | 0 | **4,00** |
| *Prorocentrum nanum* Schiller | 8 | 2 | 1 | 2 | 3 | 2076 | 3 | 7 | 1 | **2,00** |
| *Prorocentrum oblongum* (Schiller) Taylor | 3 | 1 | 1 | 2 | 1 | 63 | 1 | 0 | 0 | **1,00** |
| *Prorocentrum obtusum* Ostenfeld | 12 | 3 | 1 | 2 | 3 | 16 | 1 | 1 | 1 | **1,83** |
| *Prorocentrum ovum* (Schiller) Dodge | 3 | 1 | 1 | 1 | 1 | 2 | 1 | 0 | 0 | **0,83** |
| *Prorocentrum ponticum* Krachmalny & Terenko\* (Fig. 4, K) | 7 | 2 | 4 | 4 | 1 | -1 | 0 | -1 | 0 | **4,00** |
| *Prorocentrum pyriforme* (Schiller) Hasle ex Taylor | 2 | 1 | 1 | 2 | 1 | 0 | 0 | 0 | 0 | **0,83** |
| *Prorocentrum reticulatum* Faust\* | 3 | 1 | 1 | 4 | 2 | -1 | 0 | -1 | 0 | **4,00** |
| *Prorocentrum rostratum* Stein | 2 | 1 | 1 | 4 | 2 | 1576 | 3 | 0 | 0 | **1,83** |
| *Prorocentrum rotundatum* Schiller | 4 | 2 | 1 | 4 | 2 | 207 | 2 | 1 | 1 | **2,00** |
| *Prorocentrum scutellum* Schröder (Fig. 4, L) | 22 | 3 | 1 | 4 | 4 | 2506 | 3 | 5 | 1 | **4,00** |
| *Prorocentrum triestinum* Schiller | 4 | 2 | 1 | 4 | 1 | 14276 | 3 | 0 | 0 | **1,83** |
| *Prorocentrum vaginula* (Stein) Dodge | 12 | 3 | 1 | 2 | 2 | 128 | 2 | 0 | 0 | **1,67** |
| *Prosoaulax lacustris* (Stein) Calado & Moestrup | 4 | 2 | 1 | 4 | 1 | 113 | 2 | 0 | 0 | **1,67** |
| *Protoceratium areolatum* Kofoid (Fig. 4, M) | 8 | 2 | 1 | 4 | 1 | 474 | 2 | 35 | 2 | **4,00** |
| *Protoceratium reticulatum* (Claparède & Lachmann) Bütschli\* (Fig. 4, N) | 38 | 4 | 4 | 4 | 4 | 4247 | 3 | 41 | 2 | **4,00** |
| *Protoceratium spinulosum* (Murray & Whitting) Schiller | 1 | 1 | 1 | 4 | 1 | 30 | 1 | 0 | 0 | **1,33** |
| *Protoperidinium abei* (Paulsen) Balech | 3 | 1 | 1 | 4 | 1 | 169 | 2 | 0 | 0 | **1,50** |
| *Protoperidinium achromaticum* (Levander) Balech\* (Fig. 4, O) | 16 | 3 | 3 | 4 | 3 | 52 | 1 | 2 | 1 | **4,00** |
| *Protoperidinium asymmetricum* (Abé) Balech<sup>+</sup> (Fig. 4, P) | 0 | 0 | 0 | 3 | 1 | 9 | 1 | 0 | 0 | **4,00** |
| *Protoperidinium bimucronatum* (Schiller) Balech | 1 | 1 | 1 | 2 | 1 | -1 | 0 | -1 | 0 | **0,00** |
| *Protoperidinium bipes* (Paulsen) Balech\* (Fig. 4, Q) | 38 | 4 | 2 | 2 | 4 | 19907 | 3 | 8 | 1 | **4,00** |
| *Protoperidinium brevipes* (Paulsen) Balech\* (Fig. 4, R) | 30 | 3 | 3 | 4 | 4 | 6117 | 3 | 5 | 1 | **4,00** |
| *Protoperidinium brochii* (Kofoid & Swezy) Balech\* (Fig. 4, S) | 23 | 3 | 3 | 4 | 4 | 2007 | 3 | 0 | 0 | **4,00** |
| *Protoperidinium bulla* (Meunier) Balech | 2 | 1 | 1 | 1 | 1 | 7 | 1 | 3 | 1 | **1,00** |
| *Protoperidinium cerasus* (Paulsen) Balech<sup>+</sup> (Fig. 4, T) | 0 | 0 | 0 | 4 | 1 | 3953 | 3 | 0 | 0 | **4,00** |
| *Protoperidinium claudicans* (Paulsen) Balech\* (Fig. 5, A) | 15 | 3 | 4 | 4 | 2 | 1304 | 2 | 0 | 0 | **4,00** |
| *Protoperidinium compressum* (Abé) Balech | 1 | 1 | 1 | 2 | 1 | 68 | 1 | 0 | 0 | **1,00** |
| *Protoperidinium conicoides* (Paulsen) Balech | 9 | 2 | 1 | 4 | 3 | 1120 | 2 | 0 | 0 | **2,00** |
| *Protoperidinium conicum* (Gran) Balech\* (Fig. 5, B) | 26 | 3 | 3 | 4 | 4 | 7415 | 3 | 1 | 1 | **4,00** |
| *Protoperidinium conicum* var. *concavum* (Matzenauer) Balech | 5 | 2 | 1 | 2 | 1 | -1 | 0 | -1 | 0 | **0,00** |
| *Protoperidinium crassipes* (Kofoid) Balech\* (Fig. 5, C) | 37 | 4 | 3 | 4 | 4 | 4580 | 3 | 2 | 1 | **4,00** |
| *Protoperidinium curtipes* (Jørgensen) Balech | 3 | 1 | 1 | 4 | 1 | 1548 | 3 | 0 | 0 | **1,67** |
| *Protoperidinium curvipes* (Ostenfeld) Balech (Fig. 5, D) | 6 | 2 | 1 | 4 | 1 | 527 | 2 | 0 | 0 | **4,00** |
| *Protoperidinium decipiens* (Jørgensen) Parke & Dodge | 16 | 3 | 1 | 2 | 4 | 98 | 2 | 5 | 1 | **2,17** |
| *Protoperidinium deficiens* (Meunier) Balech | 2 | 1 | 1 | 2 | 1 | 22 | 1 | 0 | 0 | **1,00** |
| *Protoperidinium depressum* (Bailey) Balech\* (Fig. 5, E) | 34 | 3 | 3 | 4 | 4 | 13135 | 3 | 5 | 1 | **4,00** |
| *Protoperidinium diabolus* (Cleve) Balech\* | 13 | 3 | 4 | 4 | 4 | 4665 | 3 | 0 | 0 | **4,00** |
| *Protoperidinium divergens* (Ehrenberg) Balech\* (Fig. 5, F) | 49 | 4 | 4 | 4 | 4 | 10076 | 3 | 33 | 2 | **4,00** |
| *Protoperidinium elegans* (Cleve) Balech | 11 | 2 | 1 | 3 | 4 | 1575 | 3 | 1 | 1 | **2,33** |
| *Protoperidinium euxinum* Krachmalny\* (Fig. 5, G) | 1 | 1 | 3 | 3 | 1 | 1 | 1 | 1 | 1 | **4,00** |
| *Protoperidinium excentricum* (Paulsen) Balech\* (Fig. 5, H) | 19 | 3 | 3 | 4 | 4 | 1248 | 2 | 2 | 1 | **4,00** |
| *Protoperidinium globulus* (Stein) Balech | 29 | 3 | 1 | 3 | 4 | 1885 | 3 | 1 | 1 | **2,50** |
| *Protoperidinium grande* (Kofoid) Balech | 4 | 2 | 1 | 4 | 1 | 8151 | 3 | 0 | 0 | **1,83** |
| *Protoperidinium granii* (Ostenfeld) Balech\* (Fig. 5, I) | 13 | 3 | 1 | 4 | 4 | 3986 | 3 | 5 | 1 | **4,00** |
| *Protoperidinium grenlandicum* (Wołoszyńska) Balech | 3 | 1 | 1 | 2 | 1 | 21 | 1 | 0 | 0 | **1,00** |
| *Protoperidinium inflatum* (Okamura) Balech | 3 | 1 | 1 | 2 | 1 | 16 | 1 | 0 | 0 | **1,00** |
| *Protoperidinium joergensenii* (Balech) Balech | 19 | 3 | 1 | 2 | 4 | -1 | 0 | -1 | 0 | **0,00** |
| *Protoperidinium leonis* (Pavillard) Balech\* (Fig. 5, J) | 11 | 2 | 1 | 4 | 1 | 4269 | 3 | 0 | 0 | **4,00** |
| *Protoperidinium leonis* var. *concavilaterale* (Kiselev) Krachmalny | 4 | 2 | 1 | 1 | 2 | -1 | 0 | -1 | 0 | **0,00** |
| *Protoperidinium longipes* Balech | 3 | 1 | 1 | 2 | 1 | 572 | 2 | 0 | 0 | **1,17** |
| *Protoperidinium longispinum* (Kofoid) Balech | 12 | 3 | 1 | 2 | 3 | 3 | 1 | 4 | 1 | **1,83** |
| *Protoperidinium macrapicatum* (Balech) Balech | 1 | 1 | 1 | 2 | 1 | -1 | 0 | -1 | 0 | **0,00** |
| *Protoperidinium marielebourae* (Paulsen) Balech | 3 | 1 | 1 | 4 | 1 | 550 | 2 | 0 | 0 | **1,50** |
| *Protoperidinium mediterraneum* (Kofoid) Balech\* (Fig. 5, K) | 2 | 1 | 3 | 4 | 1 | 1600 | 3 | 0 | 0 | **4,00** |
| *Protoperidinium mite* (Pavillard) Balech | 5 | 2 | 1 | 3 | 2 | 1746 | 3 | 0 | 0 | **1,83** |
| *Protoperidinium nudum* (Meunier) Balech | 3 | 1 | 1 | 4 | 1 | 972 | 2 | 0 | 0 | **1,50** |
| *Protoperidinium oblongum* (Schiller) Abé | 6 | 2 | 1 | 4 | 3 | 2514 | 3 | 0 | 0 | **2,17** |
| *Protoperidinium oceanicum* (Vanhöffen) Balech | 27 | 3 | 1 | 4 | 4 | 10660 | 3 | 0 | 0 | **2,50** |
| *Protoperidinium ovatum* Pouchet | 10 | 2 | 1 | 4 | 3 | 2314 | 3 | 0 | 0 | **2,17** |
| *Protoperidinium ovum* (Schiller) Balech | 1 | 1 | 1 | 4 | 1 | 2761 | 3 | 0 | 0 | **1,67** |
| *Protoperidinium pallidum* (Ostenfeld) Balech\* (Fig. 5, L) | 26 | 3 | 3 | 4 | 4 | 3153 | 3 | 0 | 0 | **4,00** |
| *Protoperidinium parthenopes* Zingone & Montresor\* | 1 | 1 | 4 | 4 | 1 | 3 | 1 | 0 | 0 | **4,00** |
| *Protoperidinium paulseni* (Pavillard) Balech\* (Fig. 5, M) | 21 | 3 | 4 | 4 | 3 | 610 | 2 | 0 | 0 | **4,00** |
| *Protoperidinium pedunculatum* (Schütt) Balech | 19 | 3 | 1 | 2 | 4 | 25 | 1 | 0 | 0 | **1,83** |
| *Protoperidinium pellucidum* Bergh\* (Fig. 5, N) | 21 | 3 | 3 | 4 | 4 | 10859 | 3 | 8 | 1 | **4,00** |
| *Protoperidinium pentagonum* (Gran) Balech\* (Fig. 5, O) | 28 | 3 | 3 | 4 | 4 | 3427 | 3 | 0 | 0 | **4,00** |
| *Protoperidinium ponticum* Vershinin & Morton\* | 2 | 1 | 4 | 4 | 1 | -1 | 0 | -1 | 0 | **4,00** |
| *Protoperidinium punctulatum* (Paulsen) Balech | 4 | 2 | 1 | 4 | 1 | 1503 | 3 | 1 | 1 | **2,00** |
| *Protoperidinium pyriforme* (Paulsen) Balech\* (Fig. 5, P) | 23 | 3 | 3 | 4 | 3 | 1472 | 3 | 0 | 0 | **4,00** |
| *Protoperidinium pyriforme* subsp. *breve* (Paulsen) Balech | 8 | 2 | 1 | 4 | 2 | 1107 | 2 | 0 | 0 | **1,83** |
| *Protoperidinium quadrioblongum* Sarai et al.\* (Fig. 5, Q) | 1 | 1 | 3 | 4 | 1 | -1 | 0 | -1 | 0 | **4,00** |
| *Protoperidinium sinaicum* (Matzenauer) Balech | 6 | 2 | 1 | 2 | 2 | 2 | 1 | 1 | 1 | **1,50** |
| *Protoperidinium solidicorne* (Mangin) Balech\* (Fig. 5, R) | 23 | 3 | 3 | 2 | 4 | 782 | 2 | 0 | 0 | **4,00** |
| *Protoperidinium spiniferum* (Schiller) Balech | 13 | 3 | 1 | 2 | 4 | 10 | 1 | 0 | 0 | **1,83** |
| *Protoperidinium steinii* (Jørgensen) Balech\* (Fig. 5, S) | 46 | 4 | 3 | 4 | 4 | 11881 | 3 | 13 | 2 | **4,00** |
| *Protoperidinium subinerme* (Paulsen) Loeblich III\* (Fig. 5, T) | 18 | 3 | 3 | 4 | 4 | 858 | 2 | 1 | 1 | **4,00** |
| *Protoperidinium thorianum* (Paulsen) Balech | 4 | 2 | 1 | 4 | 1 | 198 | 2 | 0 | 0 | **1,67** |
| *Protoperidinium tuba* (Schiller) Balech | 1 | 1 | 1 | 2 | 1 | 1116 | 2 | 0 | 0 | **1,17** |
| *Protoperidinium verrucosum* (Meunier) Balech | 1 | 1 | 1 | 2 | 1 | 0 | 0 | 1 | 1 | **1,00** |
| *Pseliodinium fusus* (Schütt) Gómez | 22 | 3 | 1 | 4 | 3 | 1063 | 2 | 0 | 0 | **2,17** |
| *Ptychodiscus noctiluca* Stein | 5 | 2 | 1 | 4 | 1 | 733 | 2 | 0 | 0 | **1,67** |
| *Pyrocystis elegans* Pavillard | 4 | 2 | 1 | 3 | 1 | -1 | 0 | -1 | 0 | **0,00** |
| *Pyrocystis fusiformis* Thomson | 3 | 1 | 1 | 3 | 1 | 216 | 2 | 0 | 0 | **1,33** |
| *Pyrocystis hamulus* Cleve | 2 | 1 | 1 | 2 | 1 | 60 | 1 | 0 | 0 | **1,00** |
| *Pyrocystis lunula* (Schütt) Schütt | 3 | 1 | 1 | 3 | 1 | 5786 | 3 | 5 | 1 | **1,67** |
| *Pyrocystis pseudonoctiluca* Wyville-Thompson | 15 | 3 | 1 | 3 | 4 | 583 | 2 | 0 | 0 | **2,17** |
| *Pyrophacus horologicum* Stein (Fig. 6, A) | 35 | 4 | 1 | 4 | 4 | 262 | 2 | 9 | 1 | **4,00** |
| *Pyrophacus steinii* (Schiller) Wall & Dale (Fig. 6, B) | 8 | 2 | 1 | 4 | 2 | 2430 | 3 | 0 | 0 | **4,00** |
| *Scaphodinium mirabile* Margalef | 3 | 1 | 1 | 3 | 1 | -1 | 0 | -1 | 0 | **0,00** |
| *Scrippsiella acuminata* (Ehrenberg) Kretschmann et al.\* (Fig. 6, C) | 41 | 4 | 4 | 4 | 4 | 1367 | 2 | 3 | 1 | **4,00** |
| *Scrippsiella phycobiana* Tillmann & Dzhembekova\* | 1 | 1 | 4 | 1 | 1 | -1 | 0 | -1 | 0 | **4,00** |
| *Scrippsiella ramonii* Montresor<sup>+</sup> (Fig. 6, D) | 0 | 0 | 0 | 2 | 1 | -1 | 0 | -1 | 0 | **4,00** |
| *Scrippsiella spinifera* Honsell & Cabrini<sup>+</sup> (Fig. 6, E) | 0 | 0 | 0 | 4 | 1 | -1 | 0 | -1 | 0 | **4,00** |
| *Scrippsiella sweeneyae* Balech ex Loeblich III | 1 | 1 | 1 | 2 | 1 | 2 | 1 | 0 | 0 | **1,00** |
| *Sourniaea diacantha* (Meunier) Gu et al. (Fig. 6, F) | 10 | 2 | 1 | 4 | 3 | 212 | 2 | 0 | 0 | **4,00** |
| *Spatulodinium pseudonoctiluca* (Pouchet) Cachon & Cachon | 9 | 2 | 1 | 3 | 2 | 837 | 2 | 1 | 1 | **1,83** |
| *Speroidium fungiforme* (Anisimova) Moestrup & Calado (Fig. 6, G) | 7 | 2 | 1 | 4 | 2 | 2 | 1 | 2 | 1 | **4,00** |
| *Sphaerodinium limneticum* Wołoszyńska | 1 | 1 | 1 | 2 | 1 | 0 | 0 | 0 | 0 | **0,83** |
| *Sphaerodinium polonicum* Wołoszyńska | 3 | 1 | 1 | 4 | 1 | -1 | 0 | -1 | 0 | **0,00** |
| *Thecadinium kofoidii* (Herdman) Schiller | 1 | 1 | 1 | 2 | 1 | 99 | 2 | 0 | 0 | **1,17** |
| *Torodinium robustum* Kofoid & Swezy | 9 | 2 | 1 | 3 | 3 | 7406 | 3 | 4 | 1 | **2,17** |
| *Torquentidium helix* (Lemmermann) Shin et al. | 7 | 2 | 1 | 3 | 2 | 185 | 2 | 0 | 0 | **1,67** |
| *Torquentidium pirum* (Schütt) Shin et al. | 7 | 2 | 1 | 3 | 3 | 7 | 1 | 0 | 0 | **1,67** |
| *Triadinium orientale* (Lindemann) Dodge | 8 | 2 | 1 | 2 | 3 | 8 | 1 | 0 | 0 | **1,50** |
| *Triadinium polyedricum* (Pouchet) Dodge | 18 | 3 | 1 | 4 | 4 | 4669 | 3 | 0 | 0 | **2,50** |
| *Triadinium sphaericum* (Murray & Whitting) Dodge | 2 | 1 | 1 | 3 | 2 | 87 | 2 | 0 | 0 | **1,50** |
| *Tripos aestuarius* var. *pavillardii* (Rampi) Gómez | 1 | 1 | 1 | 1 | 1 | -1 | 0 | -1 | 0 | **0,67** |
| *Tripos arietinus* (Cleve) Gómez | 3 | 1 | 1 | 4 | 2 | 2424 | 3 | 0 | 0 | **1,83** |
| *Tripos belone* (Cleve) Gómez | 2 | 1 | 1 | 3 | 1 | 1585 | 3 | 0 | 0 | **1,50** |
| *Tripos candelabrum* (Ehrenberg) Gómez | 8 | 2 | 1 | 4 | 2 | 7194 | 3 | 0 | 0 | **2,00** |
| *Tripos carriensis* (Gourret) Hallegraeff & Huisman | 2 | 1 | 1 | 3 | 1 | 1703 | 3 | 0 | 0 | **1,50** |
| *Tripos compressus* (Gran) Gómez | 3 | 1 | 1 | 4 | 2 | 1 | 1 | 0 | 0 | **1,50** |
| *Tripos declinatus* var. *major* (Jørgensen) Gómez | 1 | 1 | 1 | 2 | 1 | 0 | 0 | 0 | 0 | **0,83** |
| *Tripos dens* (Ostenfeld & Johannes Schmidt) Gómez | 3 | 1 | 1 | 4 | 1 | 49 | 1 | 0 | 0 | **1,33** |
| *Tripos eugrammus* (Ehrenberg) Gómez | 15 | 3 | 1 | 3 | 4 | 130 | 2 | 0 | 0 | **2,17** |
| *Tripos extensus* (Gourret) Gómez (Fig. 6, I) | 15 | 3 | 1 | 3 | 4 | 1278 | 2 | 0 | 0 | **4,00** |
| *Tripos falcatus* (Kofoid) Gómez | 4 | 2 | 1 | 3 | 1 | 1419 | 2 | 0 | 0 | **1,50** |
| *Tripos furca* (Ehrenberg) Gómez\* (Fig. 6, H) | 54 | 4 | 4 | 4 | 4 | 78677 | 4 | 220 | 3 | **4,00** |
| *Tripos furca* var. *berghii* (Lemmermann) Gómez | 7 | 2 | 1 | 2 | 3 | 1 | 1 | 0 | 0 | **1,50** |
| *Tripos fusus* (Ehrenberg) Gómez\* | 54 | 4 | 3 | 4 | 4 | 114157 | 4 | 94 | 3 | **4,00** |
| *Tripos fusus* var. *schuettii* (Lemmermann) Gómez | 1 | 1 | 1 | 2 | 1 | 64 | 1 | 0 | 0 | **1,00** |
| *Tripos gracilis* (Pavillard) Gómez | 4 | 2 | 1 | 3 | 1 | 2 | 1 | 0 | 0 | **1,33** |
| *Tripos hexacanthus* (Gourret) Gómez | 4 | 2 | 1 | 4 | 1 | 2443 | 3 | 0 | 0 | **1,83** |
| *Tripos hircus* (Schröder) Gómez | 1 | 1 | 1 | 4 | 1 | 103 | 2 | 0 | 0 | **1,50** |
| *Tripos inflatus* (Kofoid) Gómez | 12 | 3 | 1 | 3 | 3 | 289 | 2 | 0 | 0 | **2,00** |
| *Tripos intermedius* (Jørgensen) Gómez | 3 | 1 | 1 | 2 | 1 | -1 | 0 | -1 | 0 | **0,00** |
| *Tripos lineatus* (Ehrenberg) Gómez | 9 | 2 | 1 | 4 | 3 | 34512 | 4 | 0 | 0 | **2,33** |
| *Tripos longipes* (Bailey) Gómez | 5 | 2 | 1 | 4 | 1 | 28530 | 4 | 0 | 0 | **2,00** |
| *Tripos longirostrum* (Gourret) Hallegraeff & Huisman | 6 | 2 | 1 | 4 | 1 | 1936 | 3 | 0 | 0 | **1,83** |
| *Tripos macroceros* (Ehrenberg) Hallegraeff & Huisman | 7 | 2 | 1 | 3 | 2 | 45004 | 4 | 0 | 0 | **2,00** |
| *Tripos massiliensis* (Gourret) Gómez | 5 | 2 | 1 | 4 | 3 | 3846 | 3 | 0 | 0 | **2,17** |
| *Tripos massiliensis* f. *armatus* (Karsten) Gómez [reported as *Ceratium massiliense* f. *armatum* (Karsten) Schiller] | 1 | 1 | 1 | 4 | 1 | 50 | 1 | 0 | 0 | **1,33** |
| *Tripos minutus* (Jørgensen) Gómez | 8 | 2 | 1 | 3 | 2 | 5020 | 3 | 2 | 1 | **2,00** |
| *Tripos muelleri* Bory\* (Fig. 6, J) | 61 | 4 | 2 | 3 | 4 | 74788 | 4 | 39 | 2 | **4,00** |
| *Tripos muelleri* f. *atlantica* (Ostenfeld) Gómez [reported as *Ceratium tripos* var. *atlanticum* (Ostenfeld) Paulsen] | 2 | 1 | 1 | 2 | 2 | -1 | 0 | -1 | 0 | **0,00** |
| *Tripos muelleri* var. *ponticus* (Jørgensen) Gómez | 2 | 1 | 1 | 2 | 1 | -1 | 0 | -1 | 0 | **0,00** |
| *Tripos pentagonus* (Gourret) Gómez | 11 | 2 | 1 | 4 | 3 | 2247 | 3 | 0 | 0 | **2,17** |
| *Tripos pulchellus* (Schröder) Gómez (Fig. 6, K) | 6 | 2 | 1 | 3 | 1 | 1176 | 2 | 0 | 0 | **4,00** |
| *Tripos setaceus* (Jørgensen) Gómez | 2 | 1 | 1 | 4 | 1 | 1452 | 3 | 0 | 0 | **1,67** |
| *Tripos teres* (Kofoid) Gómez | 5 | 2 | 1 | 3 | 2 | 2511 | 3 | 0 | 0 | **1,83** |
| *Tripos trichoceros* (Ehrenberg) Gómez | 1 | 1 | 1 | 3 | 1 | 1923 | 3 | 0 | 0 | **1,50** |
| *Tripos volans* (Cleve) Gómez | 1 | 1 | 1 | 2 | 1 | 86 | 2 | 0 | 0 | **1,17** |
| *Unruhdinium penardii* (Lemmermann) Gottschling in Gottschling et al. | 4 | 2 | 1 | 4 | 1 | 41 | 1 | 0 | 0 | **1,50** |
| *Warnowia maculata* (Kofoid & Swezy) Lindemann | 3 | 1 | 1 | 2 | 1 | -1 | 0 | -1 | 0 | **0,00** |
| *Warnowia schuettii* (Kofoid & Swezy) Schiller | 3 | 1 | 1 | 2 | 1 | 8 | 1 | 0 | 0 | **1,00** |
| *Woloszynskia reticulata* Thompson | 1 | 1 | 1 | 2 | 1 | -1 | 0 | -1 | 0 | **0,00** |

**Table legend.** <sup>+</sup>– species reported from the BS for the first time based on our original data. Figs. 1–6– species documented by our original illustrations. \*– species whose occurrence in the Black Sea (BS) has been documentarily confirmed in previous publications. The dinoflagellate list is presented in alphabetical order. Taxonomy follows AlgaeBase (Guiry & Guiry 2026). Columns: **1**– taxonomic name; **2(N1)**– number of publications on the BS in which a given species is mentioned; **7(N2)**– number of records of the taxon in other regions of the world’s oceans according to GBIF ("-1" – indicates that the taxon is absent from GBIF); **9(N3)**– number of records of the taxon in the BS according to GBIF ("-1"– indicates that the taxon is absent from GBIF); **3(P1)**– publication rank: 1 – from 1 to 3 mentions in publications on the BS; 2 – from 4 to 11 mentions; 3 – from 12 to 34; 4 – from 35 to 61 (0 – taxon reported for the first time based on our original data); **4(P2)**– confirmation of species occurrence in the BS: 1 – mention in lists only; 2 – drawings and descriptions; 3 – LM micrographs; 4 – SEM micrographs and molecular data (for some species) (0 – taxon reported for the first time based on our original data); **5(P3)**– degree of knowledge of the species in other regions of the world’s oceans: 1 – original drawing and taxon description (holotype); 2 – drawings and descriptions by other researchers; 3 – LM micrographs; 4 – SEM micrographs; **6(P4)**– occurrence across different study periods in the BS: 1 – recorded only in one period; 2 – in two periods; 3 – in three periods; 4 – in all study periods; **8(P5)**– rank of records in the world’s oceans according to GBIF: 0 – the taxon is absent from GBIF or its name is listed in GBIF, but no occurrence data are available; 1 – from 1 to 76 records; 2 – from 79 to 1443; 3 – from 1451 to 22401; 4 – from 28530 to 114157; **10(P6)**– rank of records in the BS according to GBIF: 0 – no GBIF data for the BS or the taxon is absent from GBIF; 1 – from 1 to 9 records; 2 – from 10 to 51; 3 – from 60 to 220; 4 – from 239 to 603. **11(P)**– reliability of species occurrence in the BS: 0–1,00 – doubtful species for the BS; 1,17–2,00 – low probability of occurrence in the BS; 2,17–2,67 – moderate probability of occurrence in the BS; 4,00 – confirmed species presence in the BS. The ranges shown for P5 and P6 represent the minimum and maximum values observed within each score category; gaps between these ranges reflect the absence of intermediate values in the dataset. For the composite index P, the ranges shown are those observed within each assessment category. Documentarily confirmed taxa were assigned P = 4,00, whereas taxa absent from GBIF were generally assigned P = 0,00, with exceptions discussed in the text.

Species whose occurrence in the BS has been documentarily confirmed (drawings, micrographs, detailed descriptions) were assigned the highest probability score of 4.00, even when a species had only a single mention and no GBIF data were available. Species and infraspecific taxa lacking data profile in GBIF (columns 7 and 9) and whose presence in the BS was not confirmed beyond their mention in dinoflagellate lists were assigned a value of “-1”, and their probability of occurrence in the sea was considered to be zero “0”. In cases where a taxon is listed in GBIF, but without recorded occurrences (columns N2 and N3), its probability of occurrence in the BS was calculated according to the general scheme.

## Results and Discussion

Original studies of the BS conducted between 1986 and 2026 confirmed the occurrence of 110 dinoflagellate species and infraspecific taxa in the northwestern BS, documented by light and scanning electron microscopy (Figs. 1–6, Table 1). These include previously reported taxa: *Akashiwo sanguinea*, *Alexandrium minutum*, *A. tamarense*, *Amphidinium klebsii* f. *ponticum, Amphidoma pontica, Apocalathium aciculiferum, Archaeperidinium minutum, Azadinium spinosum, Blixaea quinquecornis, Ceratium hirundinella, Chimonodinium lomnickii, Cochlodinium pupa, Dinophysis acuminata, D. acuta, D. caudata, D. fortii, D. hastata, D. odiosa, D. ovum, D. parvula, D. sacculus, Diplopsalis lenticula, Diplopsalopsis orbicularis, Durinskia dybowskii, Ensiculifera carinata, E. tyrrhenica, Gonyaulax digitale, G. scrippsae, Gymnodinium neapolitanum, G. simplex, Gyrodinium fusiforme, G. fusus, G. lachryma, G. spirale, Herdmania litoralis, Heterocapsa rotundata, Huia caspica, Kolkwitziella acuta, Kryptoperidinium terenkoviae, Lebouridinium glaucum, Lessardia elongata, Levanderina fissa, Lingulaulax polyedra, Margalefidinium polykrikoides, Noctiluca scintillans, Oblea rotunda, Oxytoxum lohmannii, Parvodinium cunningtonii, P. elpatiewskyi, Peridiniella sphaeroidea, Peridinium bipes, P. cinctum, P. willei, Phalacroma acutum, P. rotundatum, P. rudgei, Polykrikos kofoidi, Preperidinium meunieri, Prorocentrum compressum, P. cordatum, P. dentatum, P. lima, P. micans, P. micans* f. *duplex, P. ponticum, P. scutellum, Protoceratium areolatum, P. reticulatum, Protoperidinium achromaticum, P. bipes, P. brevipes, P. brochii, P. claudicans, P. conicum, P. crassipes, P. curvipes, P. depressum, P. divergens, P. euxinum, P. excentricum, P. granii, P. leonis, P. mediterraneum, P. pallidum, P. paulseni, P. pellucidum, P. pentagonum, P. pyriforme, P. quadrioblongum, P. solidicorne, P. steinii, P. subinerme, Pyrophacus horologicum, P. steinii, Scrippsiella acuminata, Sourniaea diacantha, Speroidium fungiforme, Tripos extensus, T. furca, T. muelleri,* and *T. pulchellus,* along with nine species reported from the BS for the first time – *Azadinium obesum, Ceratium brachyceros, Heterocapsa pygmaea, Naiadinium polonicum, Peridinium volzii, Protoperidinium asymmetricum, P. cerasus, Scrippsiella ramonii,* and *S. spinifera*. *Parvodinium cunningtonii, P. elpatiewskyi, Peridinium bipes, P. cinctum,* and *P. willei* are probably transient components of the Black Sea plankton, introduced through river runoff.

**Figure 1.**
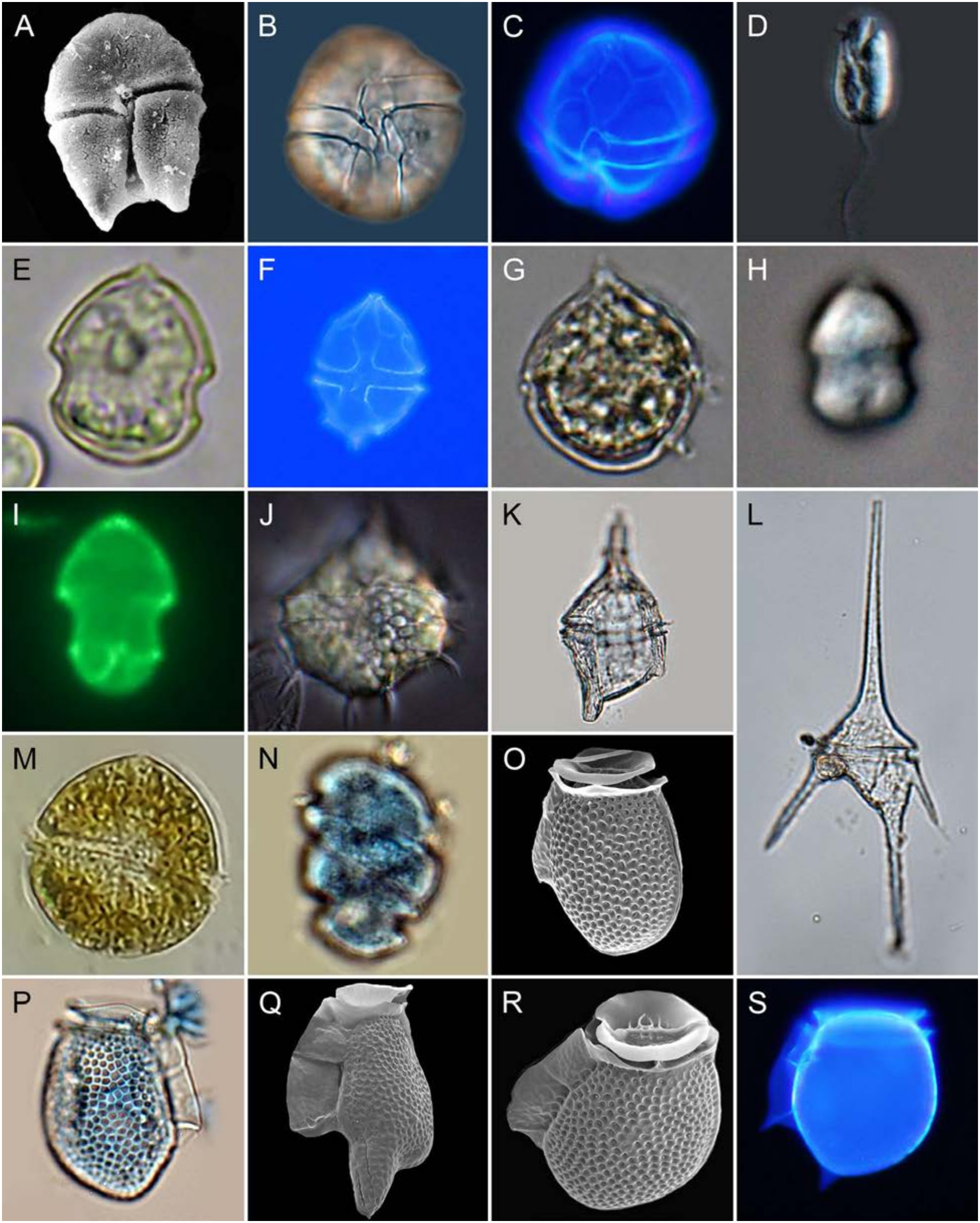
Dinoflagellata of the Black Sea. A– Akashiwo sanguinea, B– Alexandrium minutum, C– A. tamarense, D– Amphidinium klebsii f. ponticum, E– Amphidoma pontica, F– Apocalathium aciculiferum, G– Archaeperidinium minutum, H– Azadinium obesum, I– A. spinosum, J– Blixaea quinquecornis, K– Ceratium brachyceros, L– C. hirundinella, M– Chimonodinium lomnickii, N– Cochlodinium pupa, O– Dinophysis acuminata, P– D. acuta, Q– *D. caudata*, R– *D. fortii*, S– *D. hastata*. Original micrographs by the authors.

**Figure 2.**
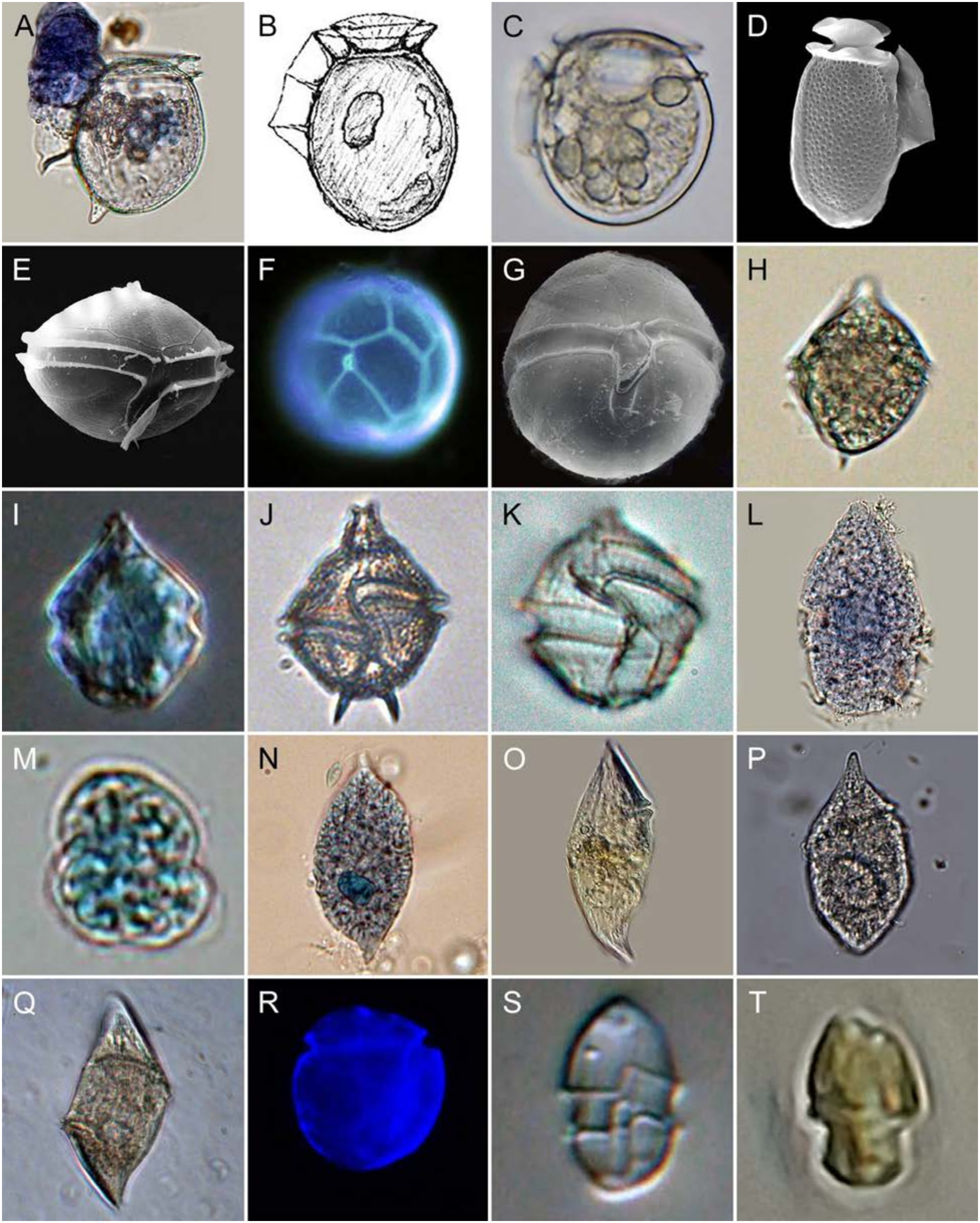
Dinoflagellata of the Black Sea. A– Dinophysis odiosa, B– D. ovum, C– D. parvula, D– D. sacculus, E– Diplopsalis lenticula, F– Diplopsalopsis orbicularis, G– Durinskia dybowskii, H– Ensiculifera carinata, I– E. tyrrhenica, J– Gonyaulax digitale, K– G. scrippsae, L– Gymnodinium neapolitanum, M– G. simplex, N– Gyrodinium fusiforme, O– G. fusus, P– G. lachryma, Q– G. spirale, R– Herdmania litoralis, S– Heterocapsa pygmaea, T– H. rotundata. Original micrographs by the authors.

**Figure 3.**
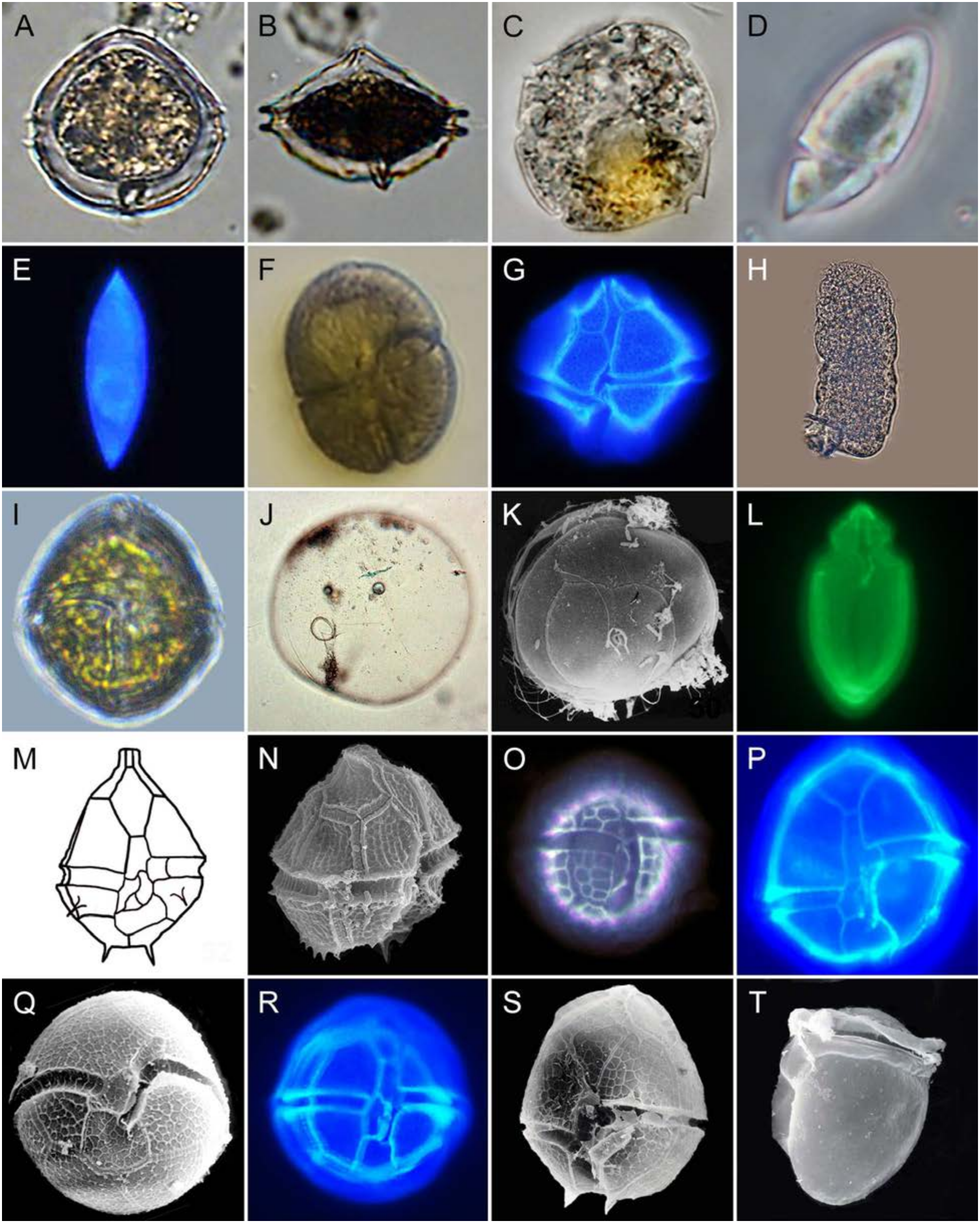
Dinoflagellata of the Black Sea. A– Huia caspica, B– Kolkwitziella acuta, C– Kryptoperidinium terenkoviae, D– Lebouridinium glaucum, E– Lessardia elongata, F– Levanderina fissa, G– Lingulaulax polyedra, H– Margalefidinium polykrikoides, I– Naiadinium polonicum, J– Noctiluca scintillans, K– Oblea rotunda, L– Oxytoxum lohmannii, M– Parvodinium cunningtonii, N– P. elpatiewskyi, O– Peridiniella sphaeroidea, P–Peridinium bipes, Q– P. cinctum, R– P. volzii, S– P. willei, T– Phalacroma acutum. Original micrographs by the authors.

**Figure 4.**
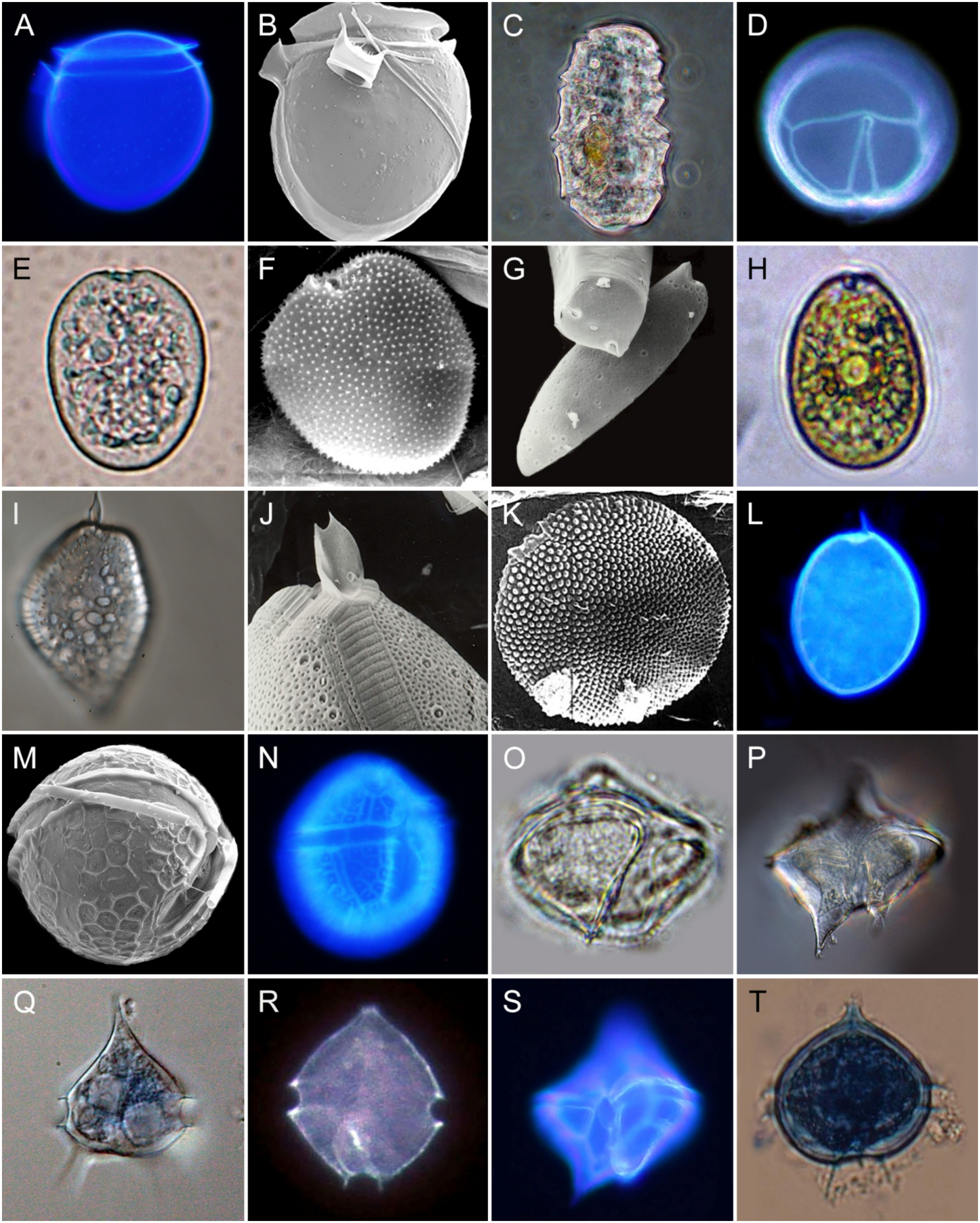
Dinoflagellata of the Black Sea. A– Phalacroma rotundatum, B– P. rudgei, C– Polykrikos kofoidi, D– Preperidinium meunieri, E– Prorocentrum compressum, F– P. cordatum, G– P. dentatum, H– P. lima, I– P. micans, J– P. micans f. duplex, K– P. ponticum, L– P. scutellum, M– Protoceratium areolatum, N– P. reticulatum, O– Protoperidinium achromaticum, P– P. asymmetricum, Q– P. bipes, R– P. brevipes, S– P. brochii, T– P. cerasus. Original micrographs by the authors.

**Figure 5.**
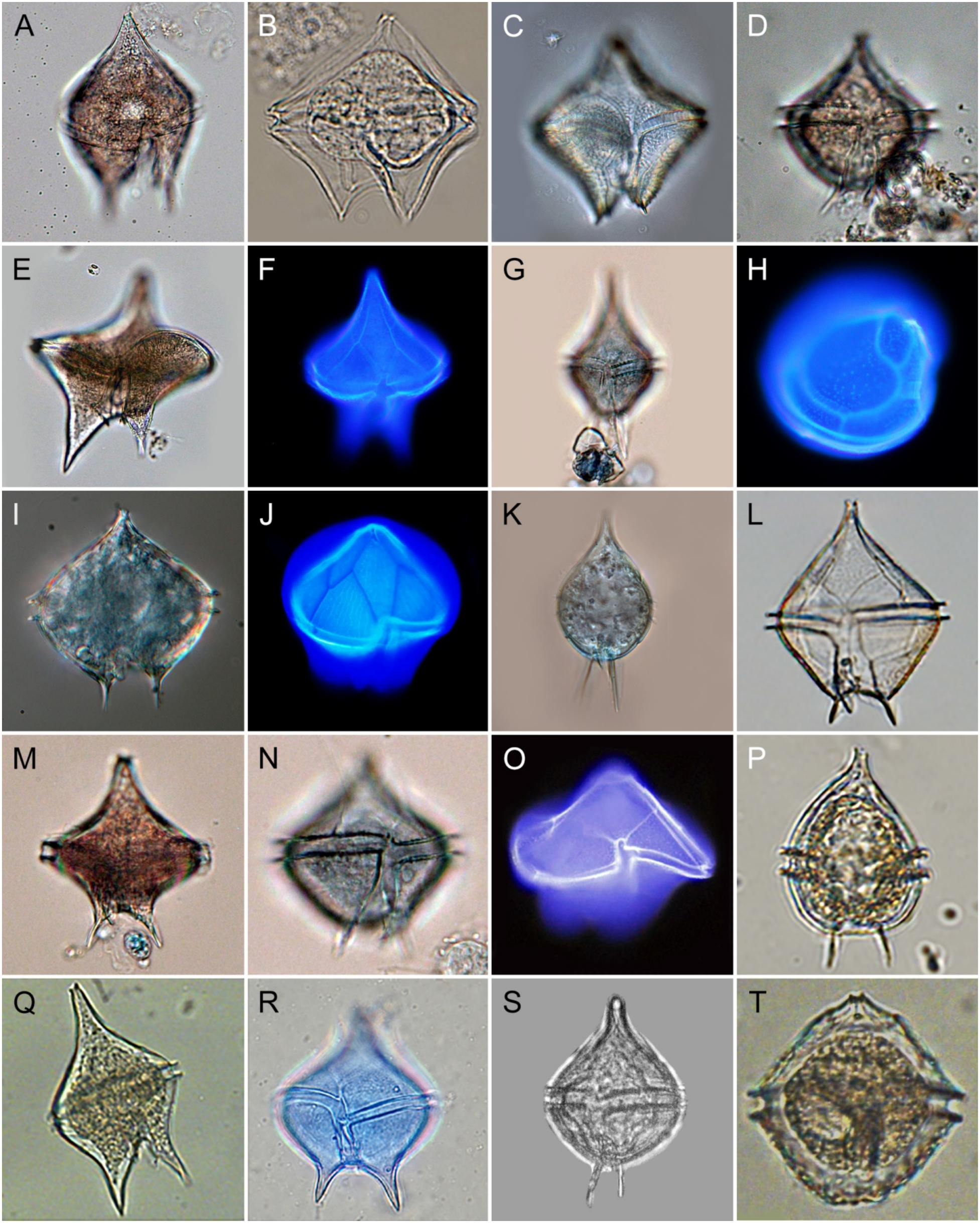
Dinoflagellata of the Black Sea. A– *Protoperidinium claudicans*, B– *P. conicum*, C– *P. crassipes*, D– *P. curvipes*, E– *P. depressum*, F– *P. divergens*, G– *P. euxinum*, H– *P. excentricum*, I– *P. granii*, J– *P. leonis*, K– *P. mediterraneum*, L– *P. pallidum*, M– *P. paulseni*, N– *P. pellucidum*, O– *P. pentagonum*, P– *P. pyriforme*, Q– *P. quadrioblongum*, R– *P. solidicorne*, S– *P. steinii*, T– *P. subinerme*. Original micrographs by the authors.

**Figure 6.**
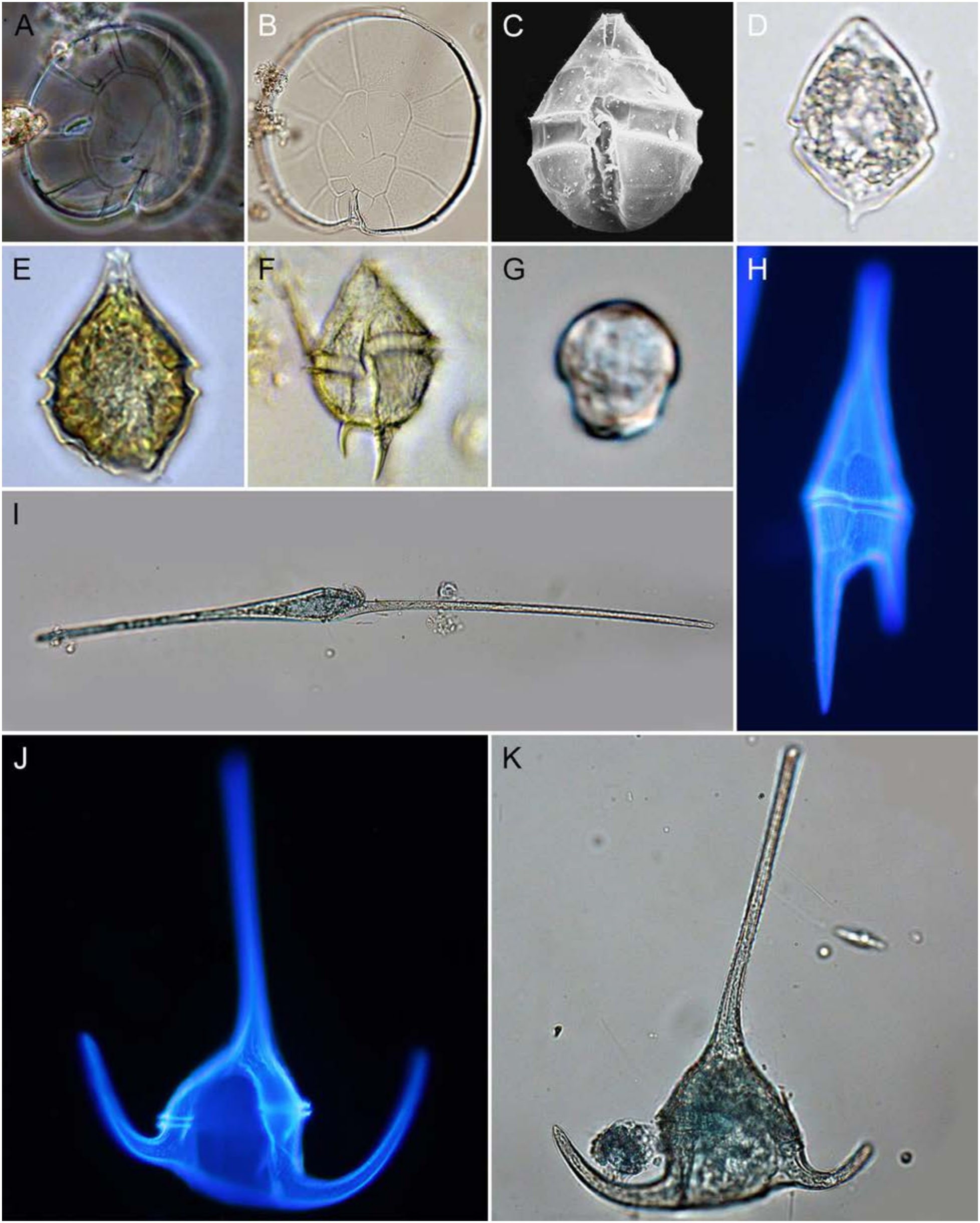
Dinoflagellata of the Black Sea. A– Pyrophacus horologicum, B– P. steinii, C– Scrippsiella acuminata, D– S. ramonii, E– S. spinifera, F– Sourniaea diacantha, G– Speroidium fungiforme, H– Tripos furca, I– T. extensus, J– T. muelleri, K– T. pulchellus. Original micrographs by the authors.

After considering all published data on the dinoflagellates of the BS and synonymy records, we concluded that throughout the entire history of research (1886–2026), a total of 434 species and infraspecific taxa have been found in the BS, excluding our original data. In the first research period (1886–1949), a total of 103 taxa were recorded; in the second (1950–1969) – 187; in the third (1970–2000) – 170; and in the fourth (2001–2026) – 422. The significant increase in the number of species in the modern period is associated with the growing scientific attention to dinoflagellates, advances in technical capabilities enabling the identification of previously unidentifiable taxa, and the inclusion in checklists of species already reported from the BS in earlier studies.

To facilitate the verification of the species composition of the BS dinoflagellates, we divided the complete list into groups according to the number of publications mentioning particular species for the BS: first group – from 61 to 37, second group – from 35 to 11, third group – from 10 to 2, and fourth group – species mentioned in a single publication. We also analyzed the documentary evidence of species records in the BS, the extent of knowledge about individual species, as well as the records listed in GBIF for the BS and other regions of the world’s oceans.

**The first group** includes 24 species. All of them are well-studied dinoflagellates that often numerically dominate plankton communities. Their occurrence in the BS is confirmed by drawings and micrographs obtained using LM and SEM, and their morphology has been thoroughly investigated with modern methods: *Akashiwo sanguinea, Dinophysis acuminata, D. acuta, D. caudata, D. fortii, D. sacculus, Diplopsalis lenticula, Gonyaulax polygramma, G. spinifera, Kryptoperidinium triquetrum, Lingulaulax polyedra, Phalacroma rotundatum, Prorocentrum cordatum, P. compressum, P. micans, Protoceratium reticulatum, Protoperidinium bipes, P. crassipes, P. divergens, P. steinii, Scrippsiella acuminata, Tripos furca, T. fusus,* and *T. muelleri*. All these species, with the exception of *Akashiwo sanguinea*, have been recorded in the BS throughout the entire history of its study.

**The second group** includes those mentioned in 35 to 11 publications on the BS. Occurrence of 30 species is supported by drawings, micrographs, and descriptions: *Apocalathium aciculiferum, Archaeperidinium minutum, Dinophysis hastata, Diplopsalopsis orbicularis, Gymnodinium rhomboides, Lessardia elongata, Mesoporos perforatus, Noctiluca scintillans, Oblea rotunda, Oxytoxum lohmannii, Peridiniella danica, Peridinium cinctum, Prorocentrum lima, Protoperidinium achromaticum, P. brevipes, P. brochii, P. claudicans, P. conicum, P. depressum, P. diabolus, P. excentricum, P. granii, P. leonis, P. pallidum, P. paulseni, P. pellucidum, P. pentagonum, P. pyriforme, P. solidicorne,* and *P. subinerme*.

For the majority of species in the second group, their occurrence in the BS has not been documentarily confirmed; however, GBIF provides records of their occurrence in the BS, and modern data on their morphology from other regions are also available. These species include: *Alexandrium ostenfeldii, Dinophysis sphaerica, Durinskia agilis, Gonyaulax diegensis, G. digitale, G. scrippsae, Gymnodinium simplex, G. uberrimum, G. wulffii, Gyrodinium fusiforme, G. lachryma, G. pingue, G. spirale, Levanderina fissa, Margalefidinium citron, Phalacroma pulchellum, Polykrikos kofoidi, P. schwartzii, Preperidinium meunieri*, *Pronoctiluca pelagica, Prorocentrum balticum, P. scutellum, Protoperidinium elegans, P. globulus, P. longispinum,* and *Pyrophacus horologicum*. The occurrence of more than half of these species in the BS was confirmed by our original data (Table 1).

For some species, GBIF does not provide confirmed records from the BS; however, most of them have multiple records from other regions of the world’s oceans: *Amphidinium operculatum, Dinophysis norvegica, Gymnodinium mirabile, Gyrodinium helveticum, G. nasutum, Heterocapsa rotundata, Oxytoxum variabile, Protoperidinium oceanicum* (this species is morphologically similar to *P. oblongum* and *P. claudicans*, which are often confused during identification), *P. spiniferum, Pseliodinium fusus, Pyrocystis pseudonoctiluca, Triadinium polyedricum, Tripos eugrammus, T. extensus, T. inflatus,* and *T. pentagonus.* The large number of literature records and numerous findings from other regions of the world’s oceans, as well as the generally good state of knowledge of most of these species, provide no grounds to doubt their occurrence in the BS.

For a smaller subset of species in the second group, not only is there no documentary confirmation of their presence in the BS, but modern data on their morphology are also lacking (which remains a key criterion for the identification of dinoflagellate species). However, their occurrence in the BS is supported by GBIF data. These species include *Dinophysis sphaeroidea*, *Glenodinium paululum, G. pilula, Gonyaulax cochleae, G. minima, Gymnodinium agiliforme, G. najadeum, G. neapolitanum* (confirmed by original data)*, Phalacroma ovatum, Prorocentrum obtusum, Protoperidinium decipiens, P. pedunculatum,* except for *Prorocentrum vaginula*.

Despite the relatively numerous literature records of *Protoperidinium globulus* in the BS, we doubt the presence of this species in the sea, as it has never been observed during our original investigations and can be easily confused with other spherical-celled species, such as *Protoperidinium sphaericum* (Murray & Whitting) Balech or *P. quarnerense* (Schröder) Balech. Further morphological studies using specialized techniques (Fritz & Triemer 1985) and SEM are required.

Among the insufficiently studied species (absent from GBIF) are *Cochlodinium adriaticum* and *Protoperidinium joergensenii*. The occurrence of these taxa in the BS is considered doubtful. A separate subgroup within the second group comprises freshwater species that are partially confirmed and are most likely transient components of the marine plankton (*Parvodinium inconspicuum, P. pusillum, P. umbonatum,* and *Peridinium cinctum*).

**The third group** (with 10 to 2 mentions) is the largest. As in the previous group, it includes taxa whose occurrence in the BS has been documentarily confirmed – *Alexandrium minutum, A. tamarense, Blixaea quinquecornis, Dinophysis ovum, Ensiculifera carinata, E. tyrrhenica, Gymnodinium impudicum, G. radiatum, Gyrodinium fusus, Kryptoperidinium triquetrum* var. *ponticum*, *Pentapharsodinium dalei, Prorocentrum dentatum, P. micans* f. *duplex, P. ponticum, Protoceratium reticulatum, Protoperidinium mediterraneum,* and *P. ponticum*.

It also includes species merely listed in general checklists. Many of these taxa remain insufficiently studied and are known exclusively from original descriptions and illustrations, most of which date back to the first half – mid-20th century. These species can be further divided into three subgroups: (1) – those recorded in other regions of the world’s oceans and whose occurrence in the BS is supported by GBIF data (*Amphidinium lanceolatum, Cladopyxis brachiolata, Dinophysis tripos, Gonyaulax fragilis, Gymnodinium fuscum, Gyrodinium pellucidum, Prorocentrum nanum, P. rotundatum, Protoceratium areolatum, Protoperidinium punctulatum, Pyrocystis lunula, Spatulodinium pseudonoctiluca, Speroidium fungiforme, Torodinium robustum,* and *Tripos minutus*). Three of these species are also known from freshwater environments: *Durinskia oculata, Glochidinium penardiforme,* and *Opisthoaulax vorticella*.

The next subgroup (2) comprises species with a large number of records (over 100) in other regions of the world’s oceans (GBIF data), but without confirmed occurrences in the BS available in GBIF (*Alexandrium monilatum, A. pseudogonyaulax, Amphidinium acutissimum, A. flagellans, A. fusiforme, A. steinii, A. turbo, Amylax triacantha, Bysmatrum subsalsum, Ceratium cornutum, C. hirundinella*, *Cochlodinium pupa, Dinophysis amandula, D. arctica, D. irregularis, D. odiosa, D. parvula, D. recurva, D. schuttii, Diplopsalopsis bomba, Gonyaulax birostris, G. monacantha, Gymnodinium arcticum, G. aureolum, G. biconicum, G. lantzschii, G. minor, G. variabile, Gyrodinium prunus, Herdmania litoralis, Heterodinium mediterraneum, Karenia brevis, Lebouridinium glaucum, Margalefidinium polykrikoides, Micracanthodinium bacilliferum, M. setiferum, Monaster rete, Nusuttodinium amphidinioides, Oxyphysis oxytoxoides, Oxytoxum caudatum, O. gladiolus, O. milneri, O. parvum, O. reticulatum, O. scolopax, O. sphaeroideum, O. turbo, Peridiniella catenata, Phalacroma favus, Podolampas elegans, P. spinifera, Pronoctiluca acuta, P. spinifera, Prorocentrum aporum, P. gracile, P. maximum, P. rostratum, P. triestinum, Prosoaulax lacustris, Protoperidinium abei, P. conicoides, P. curtipes, P. longipes, P. marielebourae, P. mite, P. nudum, P. oblongum, P. ovatum, P. pyriforme* subsp. *breve, P. thorianum, Ptychodiscus noctiluca, Pyrocystis fusiformis, Pyrophacus steinii, Sourniaea diacantha, Torquentidium helix, Tripos arietinus, T. belone, T. candelabrum, T. carriensis, T. falcatus, T. hexacanthus, T. lineatus, T. longipes, T. longirostrum, T. macroceros, T. massiliensis, T. pulchellus, T. setaceus,* and *T. teres*). We consider the likelihood of the presence of the aforementioned species in the BS to be fairly high.

The third subgroup (3) of the third group of dinoflagellates includes species with a relatively small number of records in GBIF from other regions and only a few publications on the BS. Only a subset of these species is supported by contemporary morphological data (*Amphidinium globosum, A. klebsii, A. sphenoides, Balechina gracilis, Cochlodinium brandtii, Dinophysis punctata, D. similis, Gyrodinium britannia, Hypnodinium sphaericum, Kapelodinium vestifici, Polykrikos hartmannii, Triadinium sphaericum, Tripos compressus, T. dens,* and *T. gracilis*). Within the third group, no GBIF data are available for the following species – *Dinophysis apiculata, Gonyaulax gracilis, Gymnodinium dissimile, G. lanskoi, Oxytoxum viride, Protoperidinium curvipes, Pyrocystis elegans,* and *Scaphodinium mirabile*.

The morphology of the following species has not been confirmed using modern methods, and single records in the BS along with rare mentions in GBIF suggest that their occurrence in the BS is questionable: *Amphidinium inflatum, Cochlodinium archimedes, C. lebourae, Cystodinium bataviense, Dinophysis caudata* f. *acutiformis, D. islandica, Glenodinium obliquum, G. pulvisculus, Gonyaulax minuta, Gymnodinium antarcticum, G. arcuatum, G. auratum, G. excavatum, G. flavum, G. galeaeforme, G. gibbera, G. grammaticum, G. hamulus, G. inversum, G. lachmannii, G. lacustre, G. marinum, G. paradoxum, G. punctatum, G. pygmaeum, G. sphaericum, G. stellatum, G. sulcatum, Gyrodinium capsulatum, G. hyalinum, G. pusillum, G. wulffii, Oxytoxum adriaticum, O. mitra, Paulsenella chaetoceratis, Petalodinium porcelio, Phalacroma minutum, Polykrikos geminatus, Prorocentrum ovum, Protoperidinium bulla, P. deficiens, P. grenlandicum, P. inflatum, P. sinaicum, Pyrocystis hamulus, Torquentidium pirum, Triadinium orientale, Tripos furca* var. *berghii,* and *Warnowia schuettii*.

A number of dinoflagellates from the third subgroup are not listed in GBIF: *Amphidinium cucurbita, A. curvatum, A. manannini, A. stigmatum, Dinophysis dentata, Diplopelta asymmetrica, Diplopsalis lenticula* f. *globularis, Glenodinium behningii, G. inflatum, Gonyaulax africana, G. elegans, G. lebouriae, G. monospina, Gyrodinium cornutum, G. dorsum, G. heterostriatum, G. ovum, Heterodinium murrayi, H. sphaeroideum, Parvodinium cunningtonii, P. elpatiewskyi, Phalacroma acutum, P. rudgei*, *Plectodinium nucleovolvatum, Prorocentrum asymmetrica, P. caspicum, P. cordatum* var. *aralensis, P. pyriforme, Protoperidinium conicum* var. *concavum, P. leonis* var. *concavilaterale, Sphaerodinium polonicum, Tripos intermedius, T. muelleri* f. *atlantica, T. muelleri* var. *ponticus,* and *Warnowia maculata.* Considering the insufficient study of these taxa and the lack of documented evidence for their occurrence in the BS, as well as their absence from GBIF, it can be reasonably assumed that their presence in the BS is questionable, with the exception of described or redescribed taxa – *Amphidinium adriaticum, Gymnodinium kowalevskii* (records only in BS)*, Huia caspica, Jadwigia neglecta,* and *Kryptoperidinium triquetrum* var. *ponticum*.

Several species from the third group are freshwater species (*Borghiella pascheri, Glenodiniopsis uliginosa, Nusuttodinium aeruginosum, Palatinus apiculatus, Peridiniopsis quadridens, Peridinium bipes, P. willei,* and *Unruhdinium penardii*)*. Kolkwitziella acuta* has been recorded in both freshwater and marine environments. A total of 28 species in the third group were confirmed by our original data (Table 1).

**The fourth group** of dinoflagellates comprises taxa with only a single record in the BS. Some of them are supported by documentary evidence – *Amphidinium klebsii* f. *ponticum, Amphidoma languida, A. pontica, Azadinium luciferelloides, A. spinosum, A. trinitatum, Chimonodinium lomnickii, Heterodinium sphaeroideum, Peridiniella sphaeroidea, Protoperidinium euxinum, P. parthenopes,* and *P. quadrioblongum*.

Some taxa have been frequently recorded in other regions of the world’s oceans (GBIF data): *Corythodinium diploconus, Dinophysis infundibulus, Durinskia dybowskii, Gonyaulax turbynei, Gymnodinium cnecoides, Kofoidinium velleloides, Oxytoxum laticeps, Palaeophalacroma unicinctum, Phalacroma cuneus, P. oxytoxoides, Podolampas palmipes, Protoceratium spinulosum, Protoperidinium compressum, P. ovum, P. tuba, Thecadinium kofoidii, Tripos fusus* var. *schuettii, T. hircus, T. massiliensis* f. *armatus, T. trichoceros,* and *T. volans*.

The remaining species of the fourth group have only single records from other regions of the world’s oceans, or no data are available about them in GBIF. In our opinion, the occurrence of these taxa in the BS is doubtful: *Centrodinium intermedium, Corythodinium brunellii, C. compressum, Dinophysis cuneiformis, D. laevis, Dinosphaera palustris, Gymnodinium albulum, G. eurytopum, G. latum, G. palustre, G. paulseinii, Gyrodinium contortum, G. flavum, G. foliaceum, Phalacroma mucronatum, Protoperidinium bimucronatum, P. macrapicatum, P. verrucosum, Sphaerodinium limneticum, Tripos aestuarius* var. *pavillardii,* and *T. declinatus* var. *major,* with the exception of *Amphidoma nucula* (unpublished data by V. Velikova).

Most species from this group have not been studied using modern methods, and their records in the BS are supported by GBIF data only for two species – *Oxyrrhis marina* and *Scrippsiella sweeneyae*.

Finally, a separate subgroup within the fourth group is composed of freshwater taxa: *Ceratium hirundinella* f. *austriacum, C. hirundinella* f. *brachyceroides, C. hirundinella* f. *carinthiacum, C. hirundinella* f. *furcoides, C. hirundinella* f. *piburgense, C. hirundinella* f. *robustum, C. hirundinella* f. *silesiacum, Cystodinium cornifax, Parvodinium lubieniense, Peridinium raciborskii,* and *Woloszynskia reticulata*.

## Conclusions

Our original investigations in the northwestern Black Sea from 1986 to 2026, using light and scanning electron microscopy, confirmed the occurrence of 101 previously reported taxa and yielded nine first records for the Black Sea.

A critical analysis of publications from 1886 to 2026, with taxonomic synonyms taken into account, identified 434 species and infraspecific taxa of dinoflagellates reported from the Black Sea, 90 of which were supported by documentary evidence, including line drawings, morphological descriptions, micrographs, and occasionally molecular data. Of these, 422 appeared in publications from 2001 to 2026. This high number likely reflects increased research effort, advances in identification methods, and the inclusion of earlier records in recent checklists.

The strength of the evidence varied within each group defined by the number of publications reporting a taxon. Some repeatedly cited records remained uncertain because diagnostic characters were poorly documented or because the taxa could be confused with morphologically similar species. Diagnostic illustrations and descriptions of BS material provided the primary evidence for assessing individual records, while GBIF data supplied additional context on geographic distribution. Freshwater taxa recorded in marine samples were considered likely transient components of the plankton.

By combining original observations with published records from across the basin, we compiled a critically evaluated checklist of 443 species and infraspecific taxa for the Black Sea as a whole. The occurrence of 131 taxa is supported by documentary evidence.

Further verification should focus on taxa known chiefly from historical descriptions and on records of morphologically similar species whose diagnostic characters have yet to be documented in Black Sea material. For some taxa known only from historical descriptions, the original illustrations and diagnoses leave uncertainty about whether the reported characters distinguish them from previously described species. Where type material is available, its re-examination alongside newly collected specimens may help clarify the taxonomic status of these names.

